# RISE: fine-grained mapping of regional functional identity in individual human brains

**DOI:** 10.64898/2026.12.12.773484

**Authors:** Tongyu Zhang, Yingjie Peng, Shangzheng Huang, Xiaohan Tian, Yini He, Changsheng Dong, Yingzi Ma, Yitong Guo, Tian Gao, Hao Yan, Kaixin Li, Ning Liu, Bing Liu, Weihua Yue, Yuyanan Zhang, Ang Li

## Abstract

The cortex is a mosaic of areas whose distinct molecular, cytoarchitectonic and functional identities support its diverse functions. Yet quantifying how these identities vary across living individuals remains challenging. Here we introduce Regional Identity Signature Expression (RISE), which learns a latent space of regional identity from connectivity, gradients and dynamics in resting-state functional MRI and measures how strongly each ∼15 mm² parcel of an individual cortex expresses it. Without knowing a parcel’s location, RISE recognized its area in held-out data (93.4% accuracy; chance, 5%). Across 61 behavioral traits, it predicted nearly twice as accurately as voxel-based morphometry and 41% better than the best of 378 existing resting-state measures. Stronger identity in cognitive-control regions accompanied greater task-evoked activation and better performance. Identities became more adult-like through development. RISE revealed lower default-mode and higher action-mode identity across schizophrenia, bipolar disorder and major depression. RISE is available as a pretrained, open-source toolbox.

## Introduction

Functional specialization is a defining principle of the human cerebral cortex^1–3^. During development, the cortical sheet differentiates into areas that each acquire a distinctive regional identity and together support a diverse and flexible repertoire of functions^4,5^. Regional identities are reflected in characteristic molecular signatures^6–8^, cellular composition and cytoarchitecture^9–12^, and patterns of connectivity and function^2,13^. These specializations help explain the distinct contributions of cortical regions to brain function. Understanding differences between individuals also requires measuring how these regional characteristics vary in their expression. For example, does stronger expression of a prefrontal functional signature accompany greater cognitive ability, and how does its expression vary with development or psychiatric illness? Addressing these questions requires a quantitative measure of regional functional identity, defined here as the characteristic combination of functional properties associated with a cortical region. Such a measure must meet two requirements at once: it must capture what distinguishes one cortical region from another at a fine spatial scale, and it must quantify how individuals differ in expressing these regional characteristics.

Existing neuroimaging approaches characterize several aspects of regional functional organization. Connectional fingerprints describe regions through their patterns of interactions^14^, while individualized parcellation and areal classification identify regions within individual brains^15^. Functional alignment establishes correspondence between spatially variable patterns to support comparisons across individuals^16^. These approaches allow researchers to locate regions and compare corresponding functional properties. However, they do not directly specify how strongly and extensively a characteristic regional profile is expressed across an individual cortex. Two individuals may differ in where a prefrontal signature occurs, how closely their local profiles match it, or how much cortex expresses it. Measurements at fixed anatomical locations can mix these sources of variation^17,18^. Just as voxel-based morphometry (VBM) uses a common anatomical reference to quantify local structural variation^19–21^ (**Fig. 1a**), measuring regional signature expression requires a common functional reference. Matching profiles could then contribute to the same regional measure even when their locations differ, allowing signature expression to be compared across individuals while accommodating variation in functional topography.

**Fig. 1.**
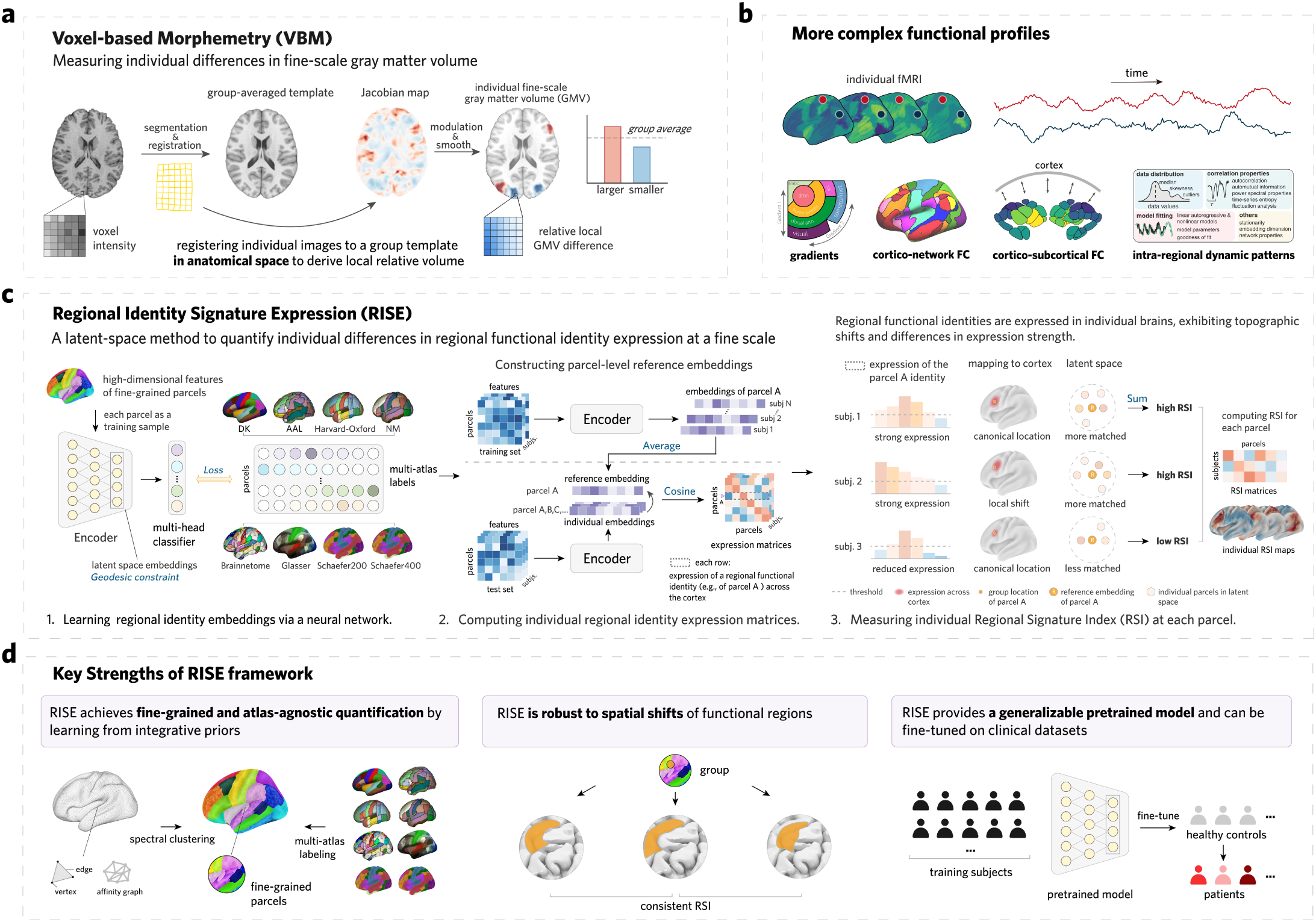
Overview of the RISE framework. **(a)** Schematic of voxel-based morphometry (VBM), which measures individual differences in fine-scale gray matter volume (GMV) by registering individual structural magnetic resonance imaging (sMRI) images to a group-averaged template. **(b)** Multifaceted functional profiles characterizing regional functional identity, including gradients, cortico-network and cortico-subcortical functional connectivity (FC), and temporal dynamics. **(c)** The Regional Identity Signature Expression (RISE) framework for measuring Regional Signature Index (RSI). Features are extracted from individual functional MRI (fMRI) for each of 7,340 fine-grained cortical parcels. The framework consists of three steps: (1) A neural network learns regional functional identity representations. Through a multi-atlas classification training strategy, the model is optimized by predicting the regional assignments for each parcel across diverse atlases. Besides the cross-entropy loss, an auxiliary geodesic constraint encourages continuity in the latent space; (2) For each parcel, the group reference embedding is constructed by averaging its embeddings across training subjects. Individual regional identity expression matrices are then computed as the cosine similarity between each subject’s parcel embeddings and the reference embeddings, within the same hemisphere. Each row in the expression matrix (e.g., outlined by the gray dashed curve) represents the degree of expression of one parcel’s canonical identity across cortical locations in an individual. (3) RSI at each parcel is quantified as the sum of expression values exceeding an adaptive threshold within the corresponding row. The right panel illustrates RSI calculation, showing the same row (corresponding to parcel A) from three subjects’ expression matrices, the cortical topography of matched parcels contributing to parcel A’s RSI, and the distribution of embeddings in latent space. Stronger expression (e.g., subj. 1, subj. 2) yields higher RSI despite shifts in locations expressing the identity, while reduced expression (e.g., subj. 3) yields lower RSI. Thus, RSI captures the strength and spatial extent of regional functional identity expression while remaining robust to individual topographic variation. Analogous to VBM, which measures relative local volume against the template, raw RSI values are normalized by the group-averaged RSI at the corresponding parcel to highlight individual differences (Methods). The resulting RSI matrix has dimensions of subjects × parcels, with each row representing an individual whole-cortex RSI map. AAL, Automated Anatomical Labeling; DK, Desikan–Killiany; NM, Neuromorphometrics. **(d)** Key strengths of the RISE framework.

Resting-state functional magnetic resonance imaging (rs-fMRI) is a practical, non-invasive and scalable candidate for this purpose: it requires no explicit task, yet a single scan yields a rich set of functional readouts^22^ (**Fig. 1b**). Connectivity describes a region’s interactions with cortical networks^23–25^ and subcortical structures^26,27^; functional gradients describe its position within cortical hierarchies^28–32^; and intrinsic dynamics characterize the temporal structure of its spontaneous activity^33–37^. These measurements provide complementary information about regional function. For example, dorsolateral prefrontal cortex (DLPFC) regions involved in cognitive control combine relatively slow intrinsic timescales^38^, association-level positions along cortical gradients^28^, connectivity with frontoparietal control networks^25^ and coupling with the mediodorsal thalamus^39^. Their combined profile may distinguish regional functional identity more precisely than any individual property. Studies of molecular regional identity have shown that learned representations can capture regional distinctions^40,41^. For individual functional imaging, the challenge is to learn these distinctions from complementary rs-fMRI measurements and establish regional references against which signature expression can be quantified despite variation in cortical location.

Here we present Regional Identity Signature Expression (RISE), a framework for learning regional functional signatures from rs-fMRI and measuring their expression in individual brains (**Fig. 1c**). RISE represents each of 7,340 cortical parcels (averaging about 15 mm² each) using 378 features derived from cortico-cortical and cortico-subcortical connectivity, macroscale gradients, intrinsic dynamics and classical local activity measures (**Fig. 1b**). A neural network receives these functional profiles without parcel coordinates and learns a latent space supervised jointly by regional labels from eight atlases spanning anatomical^42–44^, structural connectivity^45^, functional connectivity (FC)^46^ and multimodal MRI definitions^13^. This supervision integrates complementary definitions of cortical organization into a shared functional representation. Group-averaged parcel embeddings then provide fine-grained reference signatures. For each reference, RISE identifies closely matching profiles throughout the corresponding hemisphere of an individual brain and aggregates their similarities to obtain the Regional Signature Index (RSI), normalized to the reference population. RSI jointly reflects the strength and spatial extent of matching profiles without requiring them to occupy fixed locations. It therefore provides a continuous measure of signature expression for each regional reference, yielding comparable individual profiles. The pretrained framework can be adapted to new datasets using reference participants, supporting applications across populations and acquisition settings (**Fig. 1d**).

Across three datasets comprising more than 2,500 individuals, we evaluate the regional specificity, reproducibility and functional relevance of RISE. The learned representation recovers atlas-defined regional distinctions in group-averaged data from held-out individuals (up to 93.4% accuracy). RSI yields individualized profiles that are stable across scanning days and support individual identification with 98.5% accuracy, compared with 62% for an analogous measure computed directly from the input features, supporting the contribution of representation learning. Furthermore, inter-individual variability in these profiles increases along the sensorimotor–association (S–A) axis. Across 61 behavioral traits, RSI achieves a mean prediction correlation 41% higher than the best constituent readout selected by nested cross-validation and nearly twice that of VBM-derived gray matter volume (GMV). Greater DLPFC signature expression accompanies higher cognitive ability, while stronger multiple-demand (MD) system signatures accompany greater task-evoked activation and better performance across three cognitive tasks. Following adaptation using adult or healthy reference participants, RISE captures age-related variation from childhood through adolescence and shared and disorder-specific deviations in schizophrenia (SCZ), bipolar disorder (BD) and major depressive disorder (MDD). Available as a pretrained, open-source toolbox, RISE enables regional functional signature expression to be measured as an individual imaging phenotype and related to behavior, development and disease.

## Results

### Learning regional functional identity representations that generalize across participants

To learn regional functional identity at a fine scale, we subdivided the Desikan–Killiany (DK) regions^42^ into 7,340 cortical parcels using approximately equal-size spectral clustering, averaging about 15 mm² per parcel. Each parcel was then assigned regional labels from eight atlases based on different definitions of cortical organization, as detailed in the **Methods**. The parcels thus provided fine-grained measurement units, while the atlas labels supplied complementary definitions of regional identity for supervision.

For each parcel in each participant, we extracted FC with cortical networks and subcortical/cerebellar regions, macroscale gradients, intrinsic dynamics and classical local activity measures. The dynamic features included 49 measures selected from thousands of Highly Comparative Time-Series Analysis (hctsa)^36^ candidates for computational efficiency, consistency across participants and datasets, and reduced redundancy (**Methods**). An encoder integrated the resulting 378-dimensional functional profiles into a shared latent space, from which atlas-specific classifiers predicted regional assignments. Training used individual parcel profiles without parcel coordinates as inputs, encouraging representations that captured regional distinctions across atlas definitions (**Fig. 1c**).

We evaluated generalization using 290 training participants and 708 held-out test participants from the Human Connectome Project Young Adult (HCP-YA) dataset, keeping family members within the same partition. Because individual departures from group labels can reflect genuine cortical variation as well as prediction error, we assessed atlas correspondence using group-averaged functional features from the test participants. We further hypothesized that parcels closer to regional centroids would show more consistent atlas correspondence. For each atlas, we therefore evaluated accuracy across progressively more central parcel subsets, defined by percentiles of normalized geodesic distance to the regional centroid (**Methods**).

For the DK atlas, the integrated model achieved a classification accuracy of 93.4% on the group-averaged test data when evaluated on the 50% of parcels with the lowest normalized centroid distances, compared with a permutation-derived chance level of 4.6% (**Fig. 2c**). Models trained separately on each feature category all performed above chance, but the integrated model achieved the highest accuracy. Among individual feature categories, cortico-network FC yielded the highest accuracy at 87.7%, whereas the dynamics features, derived solely from local time series, still achieved a classification accuracy of 67.4%. These results support the complementary value of the functional readouts. Decoding performance across the other supervised atlases is reported in the development-related section of the **Results**. Models trained on single-run features also retained decoding performance on data from a different run (**Supplementary Fig. 1**).

**Fig. 2.**
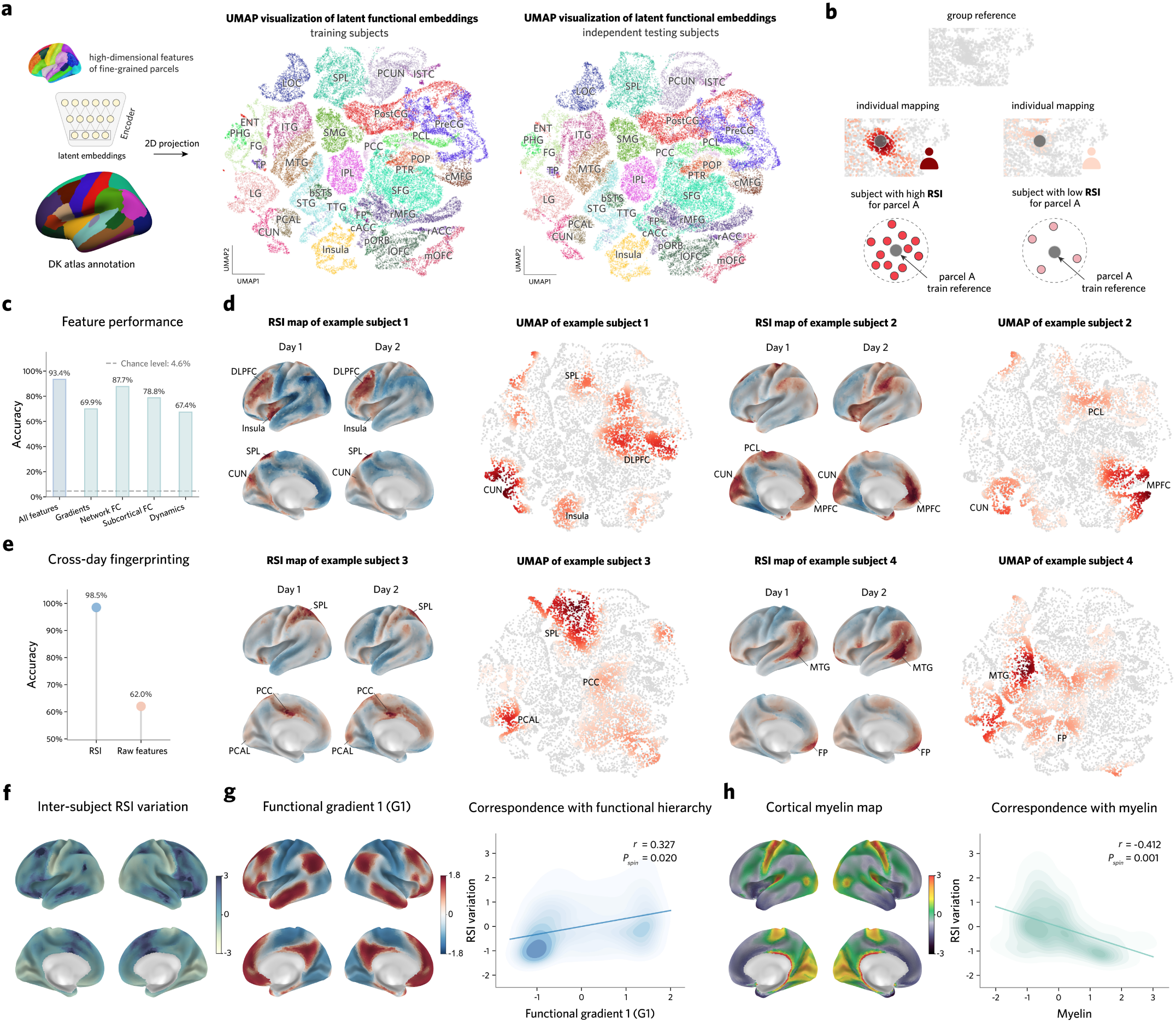
RISE learns generalizable regional functional identity representations and captures stable individual differences. **(a)** Uniform Manifold Approximation and Projection (UMAP) visualization of parcel-level latent embeddings from HCP-YA training set subjects (left) and independent test set subjects (right), annotated with DK atlas region colors and abbreviation names (the correspondence between abbreviations and full region names is provided in Supplementary Table 1). Clear regional cluster structures are visible in both sets. **(b)** Schematic illustration of individual UMAP density mapping. Group-level reference and individual embeddings are jointly projected into 2D latent space and colored by the log_2_ ratio of individual-to-group parcel density, where darker colors indicate greater relative enrichment. A subject with high RSI for a given parcel (left) shows concentrated enrichment near the group reference of parcel A, whereas a subject with low RSI (right) shows relatively sparse density, reflecting high and low expression of parcel A’s regional functional identity in the individual, respectively. **(c)** Classification performance on the DK atlas across feature categories, evaluated using the 50% of parcels with the lowest normalized centroid distances to their respective regional centroids. **(d)** RSI maps and corresponding UMAP density maps for four example subjects (subjects 1–4) across two days (Day 1 and Day 2). RSI maps from two scans acquired on the same day were averaged and z-scored across subjects. In individual UMAP density maps, gray points represent group-level reference parcels, while individual parcels are shown in red (only points with density exceeding the group reference at the corresponding location are displayed). High-density regions correspond to regions of increased RSI in the same subject. DLPFC, dorsolateral prefrontal cortex; SPL, superior parietal lobule; CUN, cuneus; PCL, paracentral lobule; MPFC, medial prefrontal cortex; PCC, posterior cingulate cortex; PCAL, pericalcarine; MTG, middle temporal gyrus; FP, frontal pole. **(e)** Cross-day individual identification accuracy based on RSI profiles versus a raw feature baseline without network training. The baseline directly used raw features as representations of regional functional identity. Analyses were conducted in 100 HCP-YA test set subjects with minimal head motion. **(f)** Spatial distribution of inter-subject RSI variation across the cortex. For visualization, the map was spatially smoothed within a 5-parcel neighborhood using a Gaussian kernel, and subsequently z-scored. **(g, h)** Spatial correspondence of the inter-subject RSI variation map with the principal functional gradient (G1) (Pearson’s *r* = 0.327, *P*_spin_ = 0.020) and the myelin map (Pearson’s *r* = −0.412, *P*_spin_ = 0.001). Statistical significance was assessed using spin permutation tests (*P*_spin_).

We next visualized the regional organization of the learned latent space using Uniform Manifold Approximation and Projection (UMAP)^47^. Parcel embeddings were averaged within groups of participants separately for the training and test sets (**Methods**). UMAP was fitted to the training-set averages and applied to the test-set averages, with points colored by DK regional labels (**Supplementary Table 1**). As shown in **Fig. 2a**, the training-set embeddings formed region-specific clusters, and the held-out embeddings showed a similar organization under the fitted projection. Together, these results support a shared representation of regional functional identity that generalizes beyond the training sample and provides a reference for quantifying individual functional signatures.

### RISE captures stable individual differences in regional functional identity

Having established generalization across participants, we next asked whether RISE could capture reproducible individual differences in regional functional identity. We computed individual RSI maps using reference embeddings from the HCP-YA training set (**Methods**). As illustrated in **Fig. 2d**, RSI maps from four example subjects exhibited distinct individual-specific spatial patterns. For visualization, RSI values at each parcel were z-scored across subjects to highlight individual deviations from the group. These patterns were consistent across scanning days within the same individual. We further visualized these differences in the latent space. Individual embeddings and group-level references were projected using the fitted UMAP, and individual points were colored by the log₂ ratio of individual-to-group parcel density (**Fig. 2b**). For example, subject 1 showed elevated RSI in the DLPFC and superior parietal lobule (SPL) across both scanning days, whereas subject 4 showed elevations in the middle temporal gyrus (MTG) and frontal pole (FP). These distinct regional patterns were accompanied by relative enrichment near the corresponding regional references in the UMAP projections, illustrating the relationship between individual cortical RSI maps and their latent-space distributions (**Fig. 2d**).

To quantify whether these profiles were sufficiently distinctive and reproducible to identify individuals, we performed cross-day fingerprinting analysis, matching each participant’s RSI map to the most strongly correlated map from the other day (**Methods**). The RSI profiles achieved an average identification accuracy of 98.5% across 100 HCP-YA subjects with minimal head motion, compared with 62% for a baseline that constructed analogous profiles directly from raw functional features without the learned encoder (**Fig. 2e and Supplementary Fig. 2**). This improvement supports the contribution of representation learning to capturing reproducible individual signatures.

We next investigated the spatial distribution of inter-subject variation in RSI maps across the cortex. Variability was greater in association cortices and lower in primary sensorimotor regions (**Fig. 2f**). To relate this pattern to macroscale cortical organization, we compared it with the principal functional gradient (G1) and cortical myelin map. The RSI variation map was significantly and positively correlated with G1 (Pearson’s *r* = 0.327, *P_spin_* = 0.020; **Fig. 2g**), which anchors the S-A axis of the brain, consistent with previous findings of greater inter-individual variability in FC^48^ and functional network topography^49,50^ in association than in unimodal cortices. Furthermore, it was negatively correlated with the cortical myelin map (Pearson’s *r* = −0.412, *P_spin_* = 0.001; **Fig. 2h**), in line with the inverse relationship reported by Cui et al.^49^. Together, these findings indicate that RISE captures stable individual differences whose spatial distribution aligns with established functional and microstructural axes of cortical organization.

### RSI predicts behavior and captures functionally meaningful individual differences

We hypothesized that variation in the expression of regional functional identities would be associated with behavioral differences across individuals. To test this hypothesis, we used RSI to predict behavioral phenotypes in the 708 HCP-YA participants held out from representation learning. We included 61 phenotypes encompassing alertness, motor and sensory function, emotion, personality, cognition, and task performance^51^ (**Supplementary Table 2**). For each phenotype, we used ridge regression with 10-fold cross-validation repeated 10 times (**Methods**; **Fig. 3a**). RSI significantly predicted phenotypes across multiple behavioral domains (**Fig. 3b**). We benchmarked RSI against two complementary measures. VBM-derived GMV, an established measure of local structural variation across individuals, provided a reference for evaluating the behavioral predictive value of the proposed functional phenotype. For phenotypes predicted by either method with *r* > 0.1 and false discovery rate (FDR) corrected *P* < 0.05, RSI significantly outperformed GMV (two-sided paired *t*-test, *P* < 0.001; **Fig. 3c and Supplementary Fig. 3**). Additionally, the best single functional readout, selected by nested cross-validation from the 378 inputs to RISE, tested the benefit of the integrated representation over its individual components. Across all 61 phenotypes, RSI achieved mean prediction accuracy nearly twice that of GMV and 41% higher than that of the best single readout, with the advantage over the latter reaching 32% for cognitive phenotypes.

**Fig. 3.**
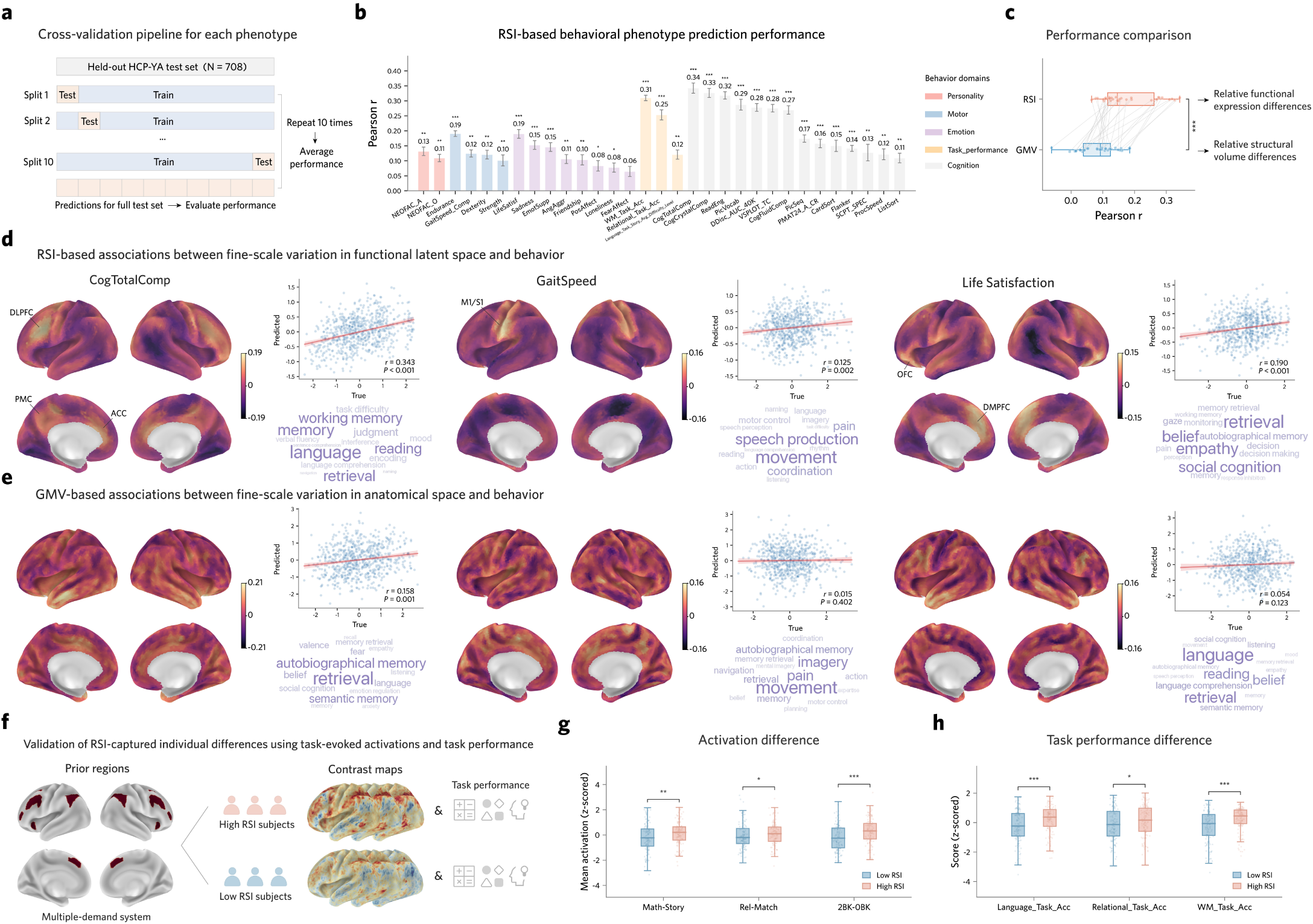
Prediction, interpretation, and validation of individual behavioral differences based on RSI. **(a)** Cross-validation pipeline for behavioral phenotype prediction. For each phenotype, the Ridge regression model was implemented using 10-times repeated 10-fold cross-validation on held-out HCP-YA test subjects. The mean prediction performance, quantified as the Pearson correlation (*r*) between predicted and actual behavioral scores, was evaluated. **(b)** RSI-based behavioral phenotype prediction performance of the union of phenotypes that were significantly predicted (*P* < 0.05, FDR-corrected) with *r* > 0.1 by either RSI or gray matter volume (GMV) derived from voxel-based morphometry (VBM). Bar plots represent mean performance with error bars indicating the standard deviation across repeated models (* *P* < 0.05, ** *P* < 0.01, *** *P* < 0.001, FDR-corrected). **(c)** Comparison of prediction performance between RSI and VBM-derived GMV. RSI reflects relative functional identity expression differences across individuals, whereas GMV reflects relative structural volume differences. Comparison was performed on the union set of phenotypes described above, using a two-sided paired-samples *t*-test. **(d)** RSI-based prediction scatter plots, brain–behavior association maps, and meta-analytic functional annotations for three representative phenotypes: ‘CogTotalComp’, ‘GaitSpeed’, and ‘Life Satisfaction’. Scatter plots show observed versus predicted scores (z-scored); red lines indicate fitted regression lines with 95% confidence intervals. Cortical maps show parcel-wise Pearson correlations between local RSI values and behavioral scores across subjects, where positive values indicate increased RSI is associated with higher behavioral scores. Word clouds visualize the top 15 functional terms from meta-analytic decoding of the association maps using Neurosynth^52^. DLPFC, dorsolateral prefrontal cortex; PMC, posterior medial cortex; ACC, anterior cingulate cortex; M1/S1, primary motor and somatosensory cortex; OFC, orbitofrontal cortex; DMPFC, dorsomedial prefrontal cortex. **(e)** GMV-based prediction scatter plots, brain–behavior association maps, and meta-analytic functional annotations for the same three phenotypes. **(f)** Schematic of the task-based validation of RSI-captured individual differences. Subjects were stratified into High-RSI (top 20%) and Low-RSI (bottom 20%) groups based on total RSI within the regions of the multiple-demand (MD) system^53^. Group differences were assessed in task-evoked activations and corresponding task performance. **(g)** Comparisons of mean task-evoked activation (z-scored) between High-RSI and Low-RSI groups across three MD-related contrasts (Math–Story, Relational–Match, and 2BK–0BK; 2BK, 2-back; 0BK, 0-back). Mean activations were extracted from the activated regions (Z > 2.32) within each contrast. **(h)** Comparisons of task performance scores (z-scored) between High-RSI and Low-RSI groups across the corresponding cognitive tasks (Language Task Accuracy, Relational Task Accuracy, and Working Memory Task Accuracy). For all boxplots in **(g)** and **(h)**, center lines indicate medians, box boundaries represent the 25th and 75th percentiles, and whiskers extend to the most extreme data points within 1.5× the interquartile range (IQR). Statistical significance was assessed using one-sided Mann–Whitney U tests with FDR correction (* *P* < 0.05, ** *P* < 0.01, *** *P* < 0.001).

We next tested a central prediction of the regional identity framework: stronger regional functional signatures should accompany higher scores in behaviorally relevant domains. We examined three representative phenotypes: total cognitive ability (‘CogTotalComp’), walking speed (‘GaitSpeed’) and self-reported life satisfaction. RSI-based predictions correlated significantly with observed scores (*r* = 0.343, *P* < 0.001; *r* = 0.125, *P* = 0.002; and *r* = 0.190, *P* < 0.001, respectively; FDR-corrected; **Fig. 3d**). By comparison, GMV-based predictions yielded correlations of 0.158, 0.015 and 0.054, respectively, with only cognitive ability reaching significance after FDR correction (**Fig. 3e and Supplementary Fig. 3**). To identify the regional signatures associated with each trait, we correlated parcel-wise RSI with behavioral scores across participants (**Fig. 3d**). Individuals with stronger signatures in higher-order association cortices, including the DLPFC, posterior medial cortex (PMC) and anterior cingulate cortex (ACC), had higher total cognitive scores, consistent with these regions’ established roles in cognitive control and executive function. The regional pattern differed across behavioral domains: faster walking was associated most strongly with signatures in primary motor and somatosensory cortex (M1/S1), whereas greater life satisfaction was associated with signatures in orbitofrontal cortex (OFC) and dorsomedial prefrontal cortex (DMPFC). These anatomically differentiated associations support a central interpretation of RSI: the strength of a regional functional signature carries information about individual differences in related abilities and behaviors. In contrast, we also computed parcel-wise correlation maps between GMV and these behavioral phenotypes (**Fig. 3e**). However, the associations were scattered across the cortex, without clear phenotype-specific spatial patterns.

To functionally characterize these regional associations, we compared the parcels showing the strongest absolute correlations with Neurosynth^52^ term-based activation maps (**Methods**). Terms with high spatial overlap included ‘working memory’ and ‘language’ for cognition, ‘movement’ and ‘coordination’ for walking speed, and ‘retrieval’, ‘empathy’ and ‘social cognition’ for life satisfaction (**Fig. 3d**). These annotations provided functional context for the distinct regional patterns associated with each phenotype. By contrast, terms decoded from the GMV-based association maps were less clearly aligned with the corresponding behavioral phenotypes (**Fig. 3e**).

Having established behavioral associations, we next asked whether regional signatures measured at rest also related to the recruitment of those systems during task performance. We focused on the MD system^53^, which is engaged across diverse cognitive demands and therefore provides a common functional target for validation across several tasks. The HCP task battery^51^ includes contrasts probing arithmetic processing, relational reasoning and working-memory load, allowing us to examine whether stronger resting-state MD signatures consistently accompanied greater task-evoked activation and better performance across distinct cognitive contexts.

Among 684 test participants with complete task contrast data, we used a previously published MD mask^53^ to quantify each participant’s total RSI within the system (**Fig. 3f**). We stratified participants into High-RSI (top 20%) and Low-RSI (bottom 20%) groups and compared their task-evoked responses and behavioral accuracy (**Methods**). The High-RSI group exhibited significantly stronger mean activations than the Low-RSI group across all three MD-related task contrasts: Math–Story, Relational–Match, and 2-back–0-back (2BK–0BK) (**Fig. 3g**). These activation differences were accompanied by significantly higher accuracy in each corresponding task: Language, Relational and Working Memory (**Fig. 3h**). The consistency across three tasks links stronger resting-state MD signatures to both task-evoked functional recruitment and successful cognitive performance. Together, these findings show that RSI captures behaviorally relevant individual differences whose regional associations and task-based correlates provide a functional interpretation of the learned signatures.

### RISE captures developmental variation in regional functional identity

We hypothesized that developmental refinement of regional functional specialization would make cortical profiles increasingly recognizable to a model trained on adult regional identities. We therefore examined whether functional profiles increasingly matched adult regional identities with age, and whether this growing correspondence was accompanied by regionally distinct patterns of individual variation.

We first established the adult classification benchmark across atlas definitions and regional centroid distances in the HCP-YA test set (**Fig. 4a**). Accuracy was higher for atlases with fewer regions and increased across all atlases as evaluation was restricted to parcels closer to regional centroids. For the DK atlas, accuracy increased from 87.9% across all parcels to 97.5% in the most central subset, supporting more consistent atlas correspondence in regional cores. Using the model fine-tuned on adult data from the Lifespan Human Connectome Project Development (HCP-D), we then evaluated classification accuracy in 492 HCP-D subjects aged ≤ 18 years. Participants were divided into 20 age-ordered groups of approximately 25 participants each, and classification was evaluated using the group-averaged functional features within each group. For each atlas, accuracy was correlated with mean group age (**Methods**). The accuracy showed a strong positive association with age across all atlases, with Spearman’s *r* values ranging from 0.854 for the Automated Anatomical Labeling (AAL) atlas to 0.980 for the Neuromorphometrics (NM) atlas (all *P* < 0.001; **Fig. 4b**). Older participants thus showed functional profiles that more closely matched adult atlas-defined regional identities, consistent with the hypothesized refinement of regional functional specialization. At the individual level, RSI also predicted chronological age using cross-validated ridge regression (Pearson’s *r* = 0.795, *P* < 0.001; mean absolute error, MAE = 1.39 years; **Fig. 4c**).

**Fig. 4.**
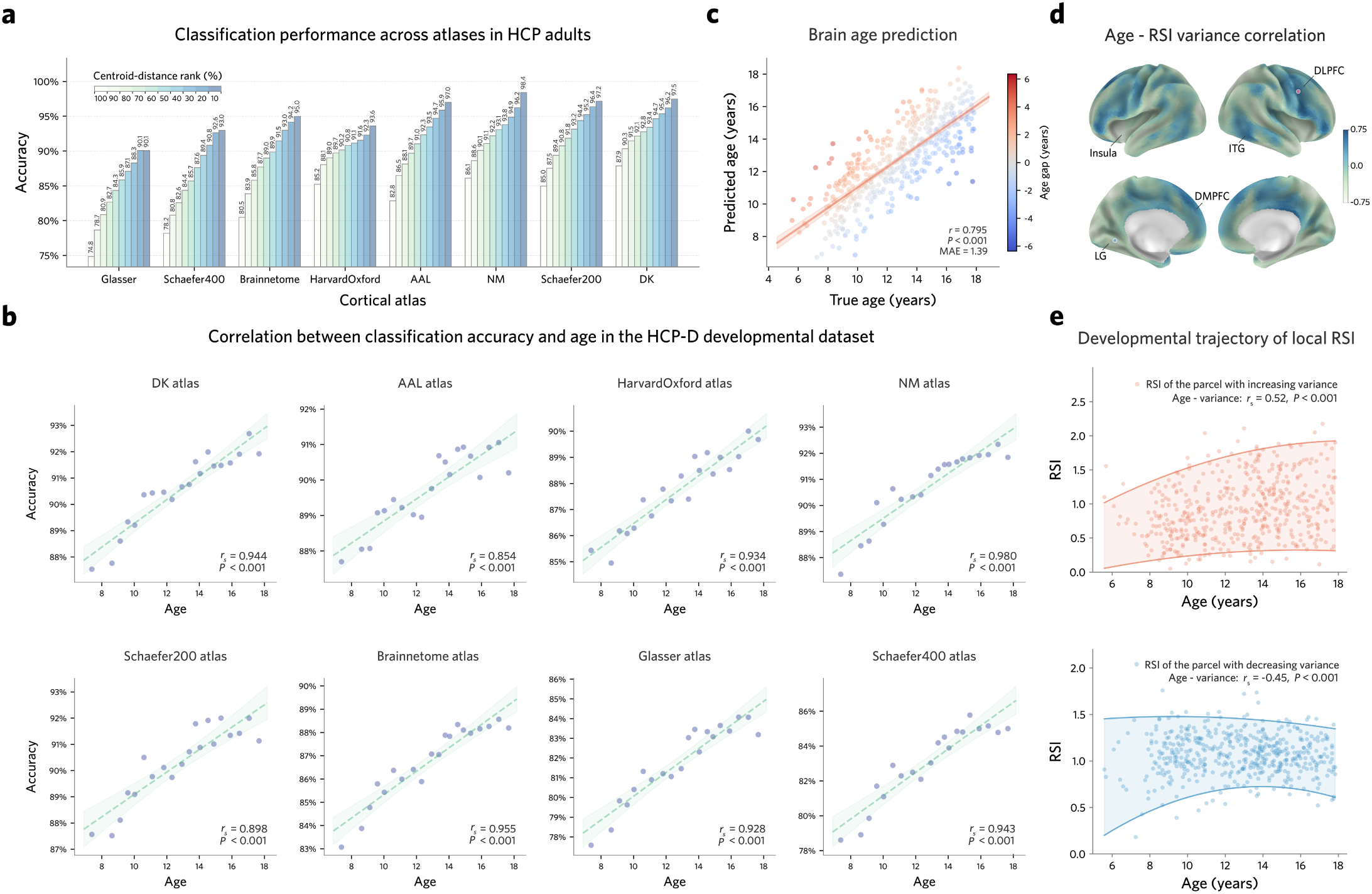
Brain age prediction and developmental variation of RSI. **(a)** Classification performance across cortical atlases in the HCP-YA adult test set, stratified by centroid-distance rank. The evaluation iteratively progressed across ten percentile thresholds, ranging from the entire parcel set (100%) down to the most core parcels (10%). AAL, Automated Anatomical Labeling; DK, Desikan–Killiany; NM, Neuromorphometrics. **(b)** Correlation between classification accuracy and age in the HCP-D developmental dataset. The subjects aged ≤ 18 years were equally divided into 20 age-ordered groups (25 subjects per group except the oldest group). For each atlas, group classification accuracy was evaluated using 50% of parcels with the lowest normalized centroid distances and correlated with the mean age of the corresponding group. Each point represents one age group. Spearman correlation coefficients (*r*_s_) and *P*-values are shown for each atlas. **(c)** Brain age prediction performance. Scatter plot illustrating the relationship between chronological age and predicted age, derived from a cross-validated Ridge regression model based on individual multi-bin RSI profiles (Pearson’s *r* = 0.795, *P* < 0.001; Mean Absolute Error, MAE = 1.39 years). **(d)** Age-related changes in inter-individual RSI variation across the cortex. A sliding window approach (the center subject along with the 10 nearest younger and 10 nearest older subjects) was used to compute inter-subject RSI variance for each parcel across subjects. The map shows Spearman correlations between parcel-wise RSI variance and age (smoothed for visualization). Regions with prominent age-related changes in variance are labeled: DLPFC, dorsolateral prefrontal cortex; ITG, inferior temporal gyrus; DMPFC, dorsomedial prefrontal cortex; LG, lingual gyrus. **(e)** Developmental trajectories of RSI in representative parcels. Top: a parcel from the DLPFC (orange point in Fig. 4d map) showing age-related increase in inter-individual variance (*r*_s_ = 0.52, *P* < 0.001); bottom: a parcel from the LG (blue point in Fig. 4d map) showing age-related decrease in variance (*r*_s_ = −0.45, *P* < 0.001). Each point represents one subject’s RSI value at the given parcel; shaded envelopes span the smoothed 1st to 99th percentile curves, illustrating the widening or narrowing of inter-individual variations across development.

As regional functional identities become more adult-like, their variation across individuals may follow distinct developmental patterns. We therefore asked which regional signatures converge across individuals and which become increasingly individualized with age. Using a sliding-window approach, we computed parcel-wise RSI variance within local age windows and correlated it with window-center age (**Methods**; **Fig. 4d**). After FDR correction (*P* < 0.05), 1,840 parcels showed significant positive correlations, whereas 3,979 showed significant negative correlations. Inter-individual variability was greater at older ages in regions including the DLPFC and inferior temporal gyrus (ITG), whereas the insula and lingual gyrus (LG) showed the opposite pattern.

Representative DLPFC and LG parcels illustrate this contrast (**Fig. 4e**). Inter-individual variance increased with age in the DLPFC parcel (*rₛ*= 0.52, *P* < 0.001) and decreased in the LG parcel (*rₛ* = −0.45, *P* < 0.001), accompanied by widening and narrowing envelopes between the 1st and 99th percentiles, respectively. These opposite trajectories follow the hierarchical order of cortical maturation. In the LG, an early-maturing visual region, inter-individual variability in RSI decreased with age, consistent with convergence on a shared perceptual identity as sensory circuits stabilize. In the DLPFC, where stronger RSI was associated with higher cognitive ability, variability instead increased with age, consistent with the protracted, experience-dependent refinement of association cortex, through which regional identity becomes a trait that differentiates individuals. The maturation of regional functional identity is therefore not a uniform approach to an adult template. It combines convergence at the sensory end of the cortical hierarchy with divergence at the association end, a dual process that may underlie the S-A gradient of inter-individual variability observed in adults.

### RISE transfers to clinical data and reveals regional functional identity deviations across psychiatric disorders

Finally, we tested whether RISE could be adapted to clinical datasets while retaining its ability to identify regional functional identities. The multi-site clinical cohort comprised 336 healthy controls (HCs) and 600 patients with SCZ (n = 197), BD (n = 83), or MDD (n = 320). We fine-tuned the pretrained model using 100 randomly selected HCs from the three sites and applied it to all patients and the remaining 236 HCs (**Methods**; **Fig. 5a**). After fine-tuning, atlas-defined regional classification performance on the clinical data was comparable to that observed in HCP-YA, supporting the transferability of the learned representations across acquisition settings (**Supplementary Fig. 4**). This transfer established a common regional functional identity reference for characterizing psychiatric differences across the clinical cohort.

**Fig. 5.**
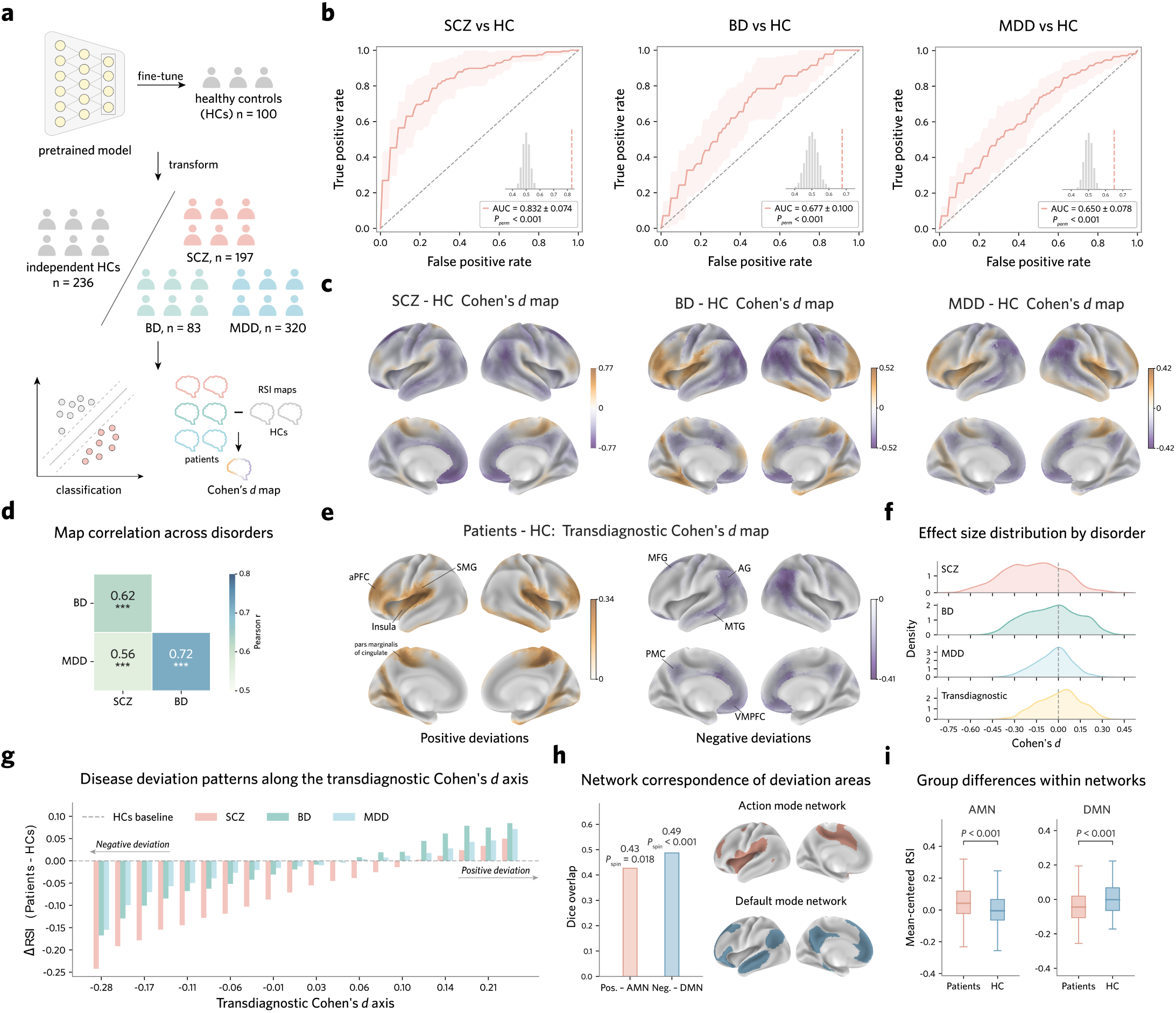
RSI characterizes deviations in psychiatric patients relative to healthy controls. **(a)** Overview of the analysis pipeline. The pretrained RISE model was fine-tuned using 100 randomly selected HCs and subsequently applied to compute RSI for all patients (SCZ, n = 197; BD, n = 83; MDD, n = 320) and the remaining independent HCs (n = 236). **(b)** Classification performance in distinguishing each psychiatric disorder from HCs using individual multi-bin RSI profiles. Receiver operating characteristic (ROC) curves are shown, with area under the curve (AUC) values reported as mean ± standard deviation across cross-validation folds. Inset histograms show the null distribution from permutation tests; dashed red lines indicate the observed AUC. Statistical significance was evaluated via permutation tests (5,000 permutations). **(c)** Disease-specific Cohen’s *d* maps (Patients − HCs) for SCZ, BD, and MDD. Warm colors indicate positive deviations (increased RSI in patients); cool colors indicate negative deviations (decreased RSI in patients). **(d)** Spatial correlations between disease-specific Cohen’s *d* maps across the three disorders. Statistical significance was assessed using spin permutation tests (5,000 permutations). *** *P* < 0.001. **(e)** Transdiagnostic Cohen’s *d* map. Individual RSI maps were mean-centered prior to computation to highlight region-specific deviations shared across disorders. Left: cortical areas with positive deviations; right: areas with negative deviations. aPFC, anterior prefrontal cortex; SMG, supramarginal gyrus; MFG, middle frontal gyrus; AG, angular gyrus; MTG, middle temporal gyrus; PMC, posterior medial cortex; VMPFC, ventromedial prefrontal cortex. **(f)** Effect size distributions of disorder-specific (SCZ, BD, MDD) and transdiagnostic Cohen’s *d* maps. **(g)** Disease deviation patterns along the transdiagnostic Cohen’s *d* axis. Cortical parcels were ranked by transdiagnostic Cohen’s *d* values and divided into 20 bins with equal numbers of parcels. For each disorder, the mean ΔRSI (patients − HCs) within each bin is shown. The dashed line indicates the HCs baseline (ΔRSI = 0). **(h)** Network correspondence of deviation regions. Brain surfaces show the spatial extent of the Action Mode Network (AMN) and Default Mode Network (DMN). The barplot shows *Dice* overlap coefficients between positive deviation areas and the AMN, and between negative deviation areas and the DMN; statistical significance was assessed using spin permutation tests (1,000 permutations). **(i)** Group differences in average mean-centered RSI within the AMN and DMN between patients and HCs. Statistical significance was assessed using two-sided Mann–Whitney U tests. Boxes indicate the interquartile range (IQR), center lines denote the median, and whiskers extend to 1.5 × IQR.

We first assessed whether the resulting individual RSI profiles contained information relevant to distinguishing patients from controls. Support vector machine (SVM) classifiers using multi-bin RSI were evaluated with nested 10-fold cross-validation (**Methods**). Classification performance exceeded chance for all three disorders (**Fig. 5b and Supplementary Fig. 5**), with the highest area under the curve (AUC) in SCZ (0.832 ± 0.074, *P_perm_* < 0.001), followed by BD (0.677 ± 0.100, *P_perm_* < 0.001) and MDD (0.650 ± 0.078, *P_perm_* < 0.001). Regional representations learned and adapted using healthy participants therefore retained sensitivity to disease-associated individual differences, supporting RSI as a candidate imaging phenotype for psychiatric characterization.

Evidence for shared neural alterations across psychiatric diagnoses^54,55^ motivated us to ask whether RSI could capture convergent regional deviations while preserving differences between disorders. We generated disorder-specific Cohen’s *d* maps (patients − HCs), controlling for site, sex, and age (**Fig. 5c**). Positive and negative Cohen’s *d* values indicate relatively increased and decreased RSI in patient groups compared with healthy participants, respectively, reflecting enhanced and attenuated expression of the canonical functional identities of the corresponding regions. The three disorders exhibited significantly correlated spatial patterns of deviation (**Fig. 5d**, *P_spin_* < 0.001). This spatial convergence was accompanied by distinct effect-size profiles: SCZ showed the most pronounced and widespread deviations, predominantly negative, whereas BD showed more prominent positive deviations and MDD showed smaller deviations with a narrower effect-size distribution (**Fig. 5f**). Thus, the regional organization of psychiatric differences extended across diagnostic boundaries, while the magnitude and direction of those differences varied among disorders.

Given the spatial correspondence among our disorder-specific maps, we examined regional functional identity deviations from a transdiagnostic perspective. We pooled patients across diagnoses to estimate an overall patient − control deviation map using Cohen’s *d*. Individual RSI maps were first mean-centered to emphasize regional deviations relative to each participant’s overall cortical level (**Methods**; **Fig. 5e**). Positive deviations involved the anterior prefrontal cortex (aPFC), supramarginal gyrus (SMG), insula, and pars marginalis of the cingulate. Negative deviations involved the middle frontal gyrus (MFG), angular gyrus (AG), MTG, PMC, and ventromedial prefrontal cortex (VMPFC). Ordering parcels by their transdiagnostic effect sizes provided a common spatial reference for comparing the three disorders. Mean patient-minus-control RSI differences across 20 bins of this ordering highlighted similarities in the direction of regional deviations, together with differences in their magnitude and profile (**Fig. 5g**).

We then asked whether this transdiagnostic pattern was organized around identifiable functional systems. Spatial correspondence was quantified using *Dice* overlap coefficients between the positive and negative deviation regions and each of the Yeo 7 networks^25^ and the 20 canonical functional networks defined by Lynch et al.^56^ (**Methods**). Among these networks, positive deviation regions showed the largest significant overlap with the Action Mode Network (AMN; *Dice* = 0.43, *P_spin_* = 0.018; **Fig. 5h**), far exceeding the second largest significant overlap with the Auditory network (*Dice* = 0.18, *P_spin_* = 0.026; **Supplementary Fig. 6**). For negative deviation regions, the largest overlap was with the Default Mode Network (DMN; *Dice* = 0.49, *P_spin_* < 0.001; **Fig. 5h**), followed by the parietal, dorsolateral and anterolateral subnetworks of DMN (*Dice* = 0.44, 0.29 and 0.27, respectively; **Supplementary Fig. 6**). Network-level comparisons likewise showed higher mean-centered RSI in the AMN and lower mean-centered RSI in the DMN in the pooled patient group (both *P* < 0.001, two-sided Mann–Whitney U tests; **Fig. 5i**). These results locate the pooled psychiatric deviations within identifiable functional systems, and converge with previous findings of psychiatric alterations: RSI elevations involved the aPFC, colocalized with the frontostriatal salience network expansion observed in MDD^56^, while abnormalities in DMN have been reported across multiple psychiatric disorders^57,58^. Together, the clinical transfer, individual-level discrimination and regional deviation maps establish the utility of RISE for quantifying disease-associated differences against a common functional reference derived from healthy participants.

## Discussion

Here, we present RISE, a latent-space framework for mapping regional functional identity in individual human brains from rs-fMRI. Without using parcel coordinates, RISE learns representations of regional functional identities in a shared latent space and derives the RSI, a fine-grained, comparable measure of how strongly and extensively each identity is expressed across an individual’s cortex. Across independent datasets, RISE characterized functionally meaningful individual differences, age-related variation, and disorder-related deviations in RSI profiles.

RISE achieves fine-scale and atlas-agnostic characterization of regional functional identity through a coordinated architecture across multiple aspects. First, fine-scale parcels provide a unified spatial basis for continuous quantification, enabling local canonical functional identity references to be established without being constrained by fixed regional boundaries. Building on these references, RISE quantifies the expression of each identity across an individual’s cortex. Second, RISE integrates complementary fMRI features from inter-regional and intra-regional measurements. Each category independently contributed to identity decoding, whereas their integration yielded the best performance. These findings suggest that regional functional identity is reflected in both a region’s intrinsic functional properties and its interactions with other brain systems. Third, RISE uses a representation-learning network to map individual functional profiles into a shared latent space. Multi-atlas supervision provides each parcel with diverse priors on cortical organization, enabling RISE to learn embeddings that capture intrinsic identity signatures from functional profiles without parcel coordinates as inputs. Soft-label supervision and geodesic distance constraints jointly guide representation learning, allowing the model to accommodate uncertainty in regional assignments while accounting for the spatial continuity and autocorrelation inherent in cortical organization^8,59^. Classification performance and consistent regional organization in UMAP projections of held-out participants support the generalizability of the learned representations, providing a foundation for quantifying individual differences with RSI.

Within the latent space, individual UMAP projections showed localized increases in density that corresponded to subject-specific RSI maps, while RSI profiles supported reliable cross-day identification. This correspondence links latent-space organization to individual cortical expression patterns. Because RSI aggregates identity expression across cortical locations rather than requiring an identity to occupy a fixed location, it remains robust to local topographic shifts while quantifying the overall expression of each identity across an individual’s cortex. The cortical distribution of inter-individual RSI variation was positively associated with S-A axis and negatively associated with cortical myelin. This pattern indicates greater variability toward association cortex and lower variability in unimodal areas^48–50^, consistent with previous findings that association cortices undergo protracted development and greater experience-related plasticity, whereas unimodal areas mature earlier^60,61^. These convergent associations suggest that RSI variation reflects established axes of cortical organization. Moreover, RSI captured behaviorally meaningful individual differences and yielded interpretable brain–behavior association maps with regional-specific patterns. For instance, higher RSI in DLPFC regions, reflecting stronger and more spatially extensive expression of corresponding functional identities across the cortex, was associated with better cognitive performance, consistent with the role of association cortices in higher-order cognition^62,63^. RSI differences within the MD system^53,64^, a distributed network recruited during cognitively demanding tasks, were further validated against task-evoked activation and task performance.

The developmental analyses demonstrated that RISE captures age-related variation in regional functional identity maturation. The accuracy in predicting regional assignments increased from childhood through adolescence, consistent with progressively closer alignment with adult atlas-defined identities. However, age-related changes in inter-individual RSI variance were regionally heterogeneous. Increasing variance in the DLPFC and ITG may reflect progressive functional differentiation underlying individual differences, whereas decreasing inter-individual RSI variance in the insula and visual areas may reflect developmental convergence in regional functional signatures. These findings suggest that the emergence of adult-like regional identities is accompanied by both the consolidation of shared functional specializations and increasing differentiation of individual functional profiles. The performance of RSI in brain age prediction further supports its potential as a sensitive imaging marker for tracking developmental trajectories and constructing normative models to identify atypical neurodevelopment^65^.

We further explored the potential clinical relevance of RISE. After fine-tuning on healthy participants from the clinical cohort, the model generalized to clinical scans, and RSI-based classifiers distinguished three psychiatric disorders from HCs, indicating sensitivity to disease-related deviations beyond individual and neurodevelopmental variation. Previous studies have reported broadly attenuated transcriptomic regional identity in autism spectrum disorder^66^. Using RSI, we further observed shared patterns of regional functional identity deviation across diagnoses at the neuroimaging level. Three disorders showed correlated spatial deviation maps and systematic changes along a shared transdiagnostic axis, while retaining disorder-specific profiles. These findings suggest that different diagnostic categories may share a common dimension of alteration, in line with the transdiagnostic and dimensional research framework emphasized by the Research Domain Criteria (RDoC)^67^. In the transdiagnostic deviation map, we observed regionally distinct deviation patterns. Positive RSI deviations, indicating greater identity expression, showed the strongest spatial correspondence with the AMN, with deviations distributed across the aPFC, SMG, insula and pars marginalis of the cingulate. Given the role of the AMN, also referred to as the cingulo-opercular network (CON), in externally oriented and goal-directed control^68,69^, these deviations may reflect relatively stronger functional characteristics supporting these processes and may be relevant to information-processing dysregulation in psychiatric disorders^56^. By contrast, negative RSI deviations, indicating reduced identity expression, involved the MFG, AG, MTG, PMC and VMPFC areas and showed the strongest overlap with the DMN. This pattern may be related to dysfunction in internally oriented processes involved in self-referential, emotional and memory processing^70,71^. Previous studies have also reported functional abnormalities within related regions in patients with psychiatric disorders^56–58^. Moreover, the two modes have been proposed to counterbalance one another^68,72^. Consistent with this view, the transdiagnostic RSI deviation map may reveal a shared axis of regional functional identity reorganization, potentially associated with an imbalance between these two systems. This imbalance may contribute to clinical features involving self-boundary processing, emotion regulation and behavior^73,74^.

Several limitations warrant consideration. First, the age range covered by our developmental analyses was relatively limited. Larger datasets spanning childhood to later life could provide a more comprehensive characterization of age-related RSI variation, particularly during early neurodevelopment and late-life ageing. Second, the cross-sectional clinical data preclude assessment of within-individual RSI changes during illness progression or treatment. Longitudinal studies could assess whether RSI tracks changes in symptoms and whether baseline profiles can potentially predict treatment response. Larger clinical samples could also test whether transdiagnostic RSI dimensions support the identification of reproducible, data-driven subtypes and whether these subtypes have implications for treatment selection. Moreover, given that MDD had the largest sample size among the diagnostic groups, MDD-related effects may have contributed relatively more to the pooled transdiagnostic Cohen’s *d* map. Methodologically, RISE currently focuses on the cerebral cortex, and its applicability to subcortical structures remains untested. Subcortical nuclei often have relatively distinct anatomical characteristics^75,76^ and specialized functional roles^77^. Extending the framework to these structures may therefore require adaptations and validation of appropriate identity references. In addition, RISE currently incorporates only fMRI. Future studies could assess whether structural measures, such as the T1-weighted/T2-weighted (T1w/T2w) ratio, morphology, and diffusion-derived measures of connectivity and microstructure, provide complementary information for multimodal representations of regional identity.

In conclusion, we developed RISE, a generalizable framework for quantifying the expression of regional functional identities. By establishing RSI as an individualized, whole-cortex phenotype, RISE offers a new perspective on individual differences in cortical functional organization and their implications for behavior, development and disease.

## Methods

### Datasets

#### HCP-YA

We used data from the HCP-YA S1200 release^78^. rs-fMRI were acquired on a customized 3 T Siemens scanner at Washington University, using a gradient-echo echo-planar imaging (EPI) sequence with the following parameters: repetition time (TR) = 720 ms, echo time (TE) = 33.1 ms, flip angle = 52°, and 2 mm isotropic voxels. Scanning was conducted across two sessions (REST1 and REST2) on separate days, with each session comprising two runs acquired in opposite phase-encoding directions (left-to-right and right-to-left; 1,200 time points, 14.4 min per run). A total of 998 participants (531 females, aged 22–37 years, mean age: 28.7 ± 3.7 years) who completed four runs were included in our study. Additionally, the HCP-YA dataset provides comprehensive individual behavioral measures that assess a wide range of functions, including cognitive, motor, emotional, and other domains^51^. Individual contrast maps (*z*-statistic) derived from task-based fMRI, provided in HCP-YA, were also used in this study. The contrast maps capture individual brain activation patterns under specific task conditions. Detailed task and analysis procedures can be found in official protocols^51^.

#### HCP-D

The HCP-D Lifespan 2.0 Release^79^ recruited 652 subjects spanning an age range from preschool to adulthood from four centers in the US, including the University of Minnesota, Harvard University, Washington University in St. Louis, and the University of California, Los Angeles, aiming to investigate typical brain development. HCP-D adapted the HCP imaging protocols for developmental populations. Rs-fMRI data were acquired on a 3T Siemens Prisma scanner using a gradient-echo EPI sequence (TR = 800 ms, TE = 37 ms, 2 mm isotropic voxels). Data acquisition involved two sessions (REST1 and REST2), with each session comprising two runs (478 time points, 6.4 min per run) acquired with alternating posterior–anterior (PA) and anterior–posterior (AP) phase-encoding directions. A total of 641 participants with complete scans across all four runs were included in our study (aged 5–21 years). Data from 149 adults (81 females) were used to fine-tune the pretrained model for developmental analysis, and the resulting model was subsequently applied to the remaining 492 participants aged ≤ 18 years (267 females).

#### Brain Genomics Superstruct Project (GSP)^80^

The GSP is a multimodal data repository comprising 1,570 healthy young adults aged 18–35 years. Neuroimaging data were collected at Harvard University and Massachusetts General Hospital on matched 3 T Siemens Tim Trio scanners using a gradient-echo EPI sequence (TR = 3,000 ms, TE = 30 ms, flip angle = 85°, 3 mm isotropic voxels). One or two runs were acquired for each participant (124 time points, 6.2 min per run). A subset of 100 participants was selected using stratified sampling to ensure matched age and sex distributions. Participant IDs are presented in **Supplementary Table 3**.

#### Clinical cohort

Clinical data were obtained from previously established cross-sectional datasets at three clinical sites affiliated with Peking University: Peking University Third Hospital (PKU3), Peking University Sixth Hospital (PKU6), and the Changping Campus of Peking University Sixth Hospital (PKU6-CP). The clinical cohort included HCs and patients diagnosed with one of three psychiatric disorders: SCZ, BD, and MDD. The study was approved by the Medical Research Ethics Committees of the participating hospitals, with written informed consent obtained from all participants or their legal guardians. Demographic information and MRI acquisition parameters are summarized in **Supplementary Table 4**.

#### Schizophrenia

A total of 197 patients with SCZ were included from PKU3 (n = 83) and PKU6 (n = 114). Diagnoses were confirmed by two psychiatrists using the Structured Clinical Interview for DSM-IV Axis I Disorders, Patient Edition (SCID-I/P), according to the Diagnostic and Statistical Manual of Mental Disorders, Fourth Edition, Text Revision (DSM-IV-TR). Patients were either antipsychotic-naïve or receiving antipsychotic treatment at enrollment. Exclusion criteria included: schizoaffective disorder, depressive disorder, bipolar disorder, Alzheimer’s disease, intellectual disability, pervasive developmental disorder, delirium, dementia, memory impairment, or other cognitive disorders; substance-induced psychiatric disorders; severe or unstable somatic diseases, or confirmed diabetes, thyroid disease, hypertension, and cardiovascular disease; narrow-angle glaucoma; a history of epilepsy or febrile convulsions; receipt of modified electroconvulsive therapy (mECT) within six months before enrollment; pregnancy, lactation, or planning to conceive; and contraindications to MRI. Medication status and concomitant psychotropic medication use at enrollment were recorded. Participants completed a T1w structural scan and single rs-fMRI run. The T1w images were used for co-registration and spatial normalization during preprocessing. At PKU3, data were acquired using a Siemens TrioTim 3T scanner, and included a T1w scan with 1 mm isotropic voxel size and a single rs-fMRI run (gradient-echo EPI sequence, TR = 2,000 ms, TE = 30 ms, voxel size = 3.44 × 3.44 × 4.6 mm³, and 240 time points). At PKU6, data were acquired on a GE Discovery MR750 3T scanner, including 1 mm isotropic T1w and rs-fMRI (gradient-echo EPI sequence, TR = 2,000 ms, TE = 30 ms, voxel size = 3.5 × 3.5 × 4.2 mm³, 240 time points).

#### Bipolar disorder

A total of 83 patients with BD were included from PKU6 (n = 31) and PKU6-CP (n = 52). At PKU6, diagnoses were established using SCID-I/P according to DSM-IV-TR criteria for bipolar I disorder. At PKU6-CP, BD was diagnosed according to the International Classification of Diseases, Tenth Revision (ICD-10). Exclusion criteria included schizophrenia, schizoaffective disorder, intellectual disability, pervasive developmental disorder, delirium, dementia, memory impairment, or other cognitive disorders; substance-induced psychiatric disorders; severe or unstable somatic diseases, or confirmed diabetes, thyroid disease, hypertension, and cardiovascular disease; narrow-angle glaucoma; a history of epilepsy or febrile convulsions; alcohol or drug dependence; use of mECT within six months before enrollment; a current or previous history of neuroleptic malignant syndrome or severe tardive dyskinesia; current serious suicidal intent or severe agitation; inability to adhere to prescribed medication; pregnancy, lactation, or planning to conceive; and contraindications to MRI. Medication status and concomitant psychotropic medication use at enrollment, including the use of mood stabilizers, antipsychotics, and antidepressants, were recorded. Data at PKU6 were acquired using a GE Discovery MR750 3T scanner, consisting of 1 mm isotropic T1w images and rs-fMRI (gradient-echo EPI, TR = 2,000 ms, TE = 30 ms, voxel size = 3.5 × 3.5 × 4.2 mm³, 240 time points). Data at PKU6-CP were acquired on a Siemens Prisma 3T scanner, including T1w images of 0.8 mm isotropic voxels and rs-fMRI data using a gradient-echo EPI sequence (TR = 2,000 ms, TE = 34 ms, 2 mm isotropic voxels, 240 time points).

#### Major depressive disorder

A total of 320 patients with MDD were included from PKU6 (n = 213) and PKU6-CP (n = 107). At PKU6, MDD was diagnosed according to DSM-IV-TR criteria using the Mini-International Neuropsychiatric Interview (MINI, version 5.0). Patients were either antidepressant-naïve or had received selective serotonin reuptake inhibitors (SSRIs) before enrollment. At PKU6-CP, MDD diagnoses were established according to ICD-10 criteria. Exclusion criteria included other psychiatric disorders, including schizophrenia, bipolar disorder, substance-induced disorders, clinically diagnosed cognitive impairment, personality disorders, or intellectual disability; neurological or organic brain disorders, including stroke, cerebral hemorrhage, brain tumors, Parkinson’s disease, epilepsy, and a history of severe traumatic brain injury; severe somatic diseases, including cardiovascular, cerebrovascular, respiratory, hepatic, or renal diseases, or malignant tumors; unstable somatic conditions, such as inadequately controlled hypertension, diabetes; receipt of mECT within one month before enrollment, or ongoing systematic psychotherapy; current severe impulsive behavior or attempts at self-harm or suicide; pregnancy, lactation, or plans to conceive; and contraindications to MRI. Medication status and concomitant psychotropic medication use at enrollment were recorded. The imaging protocols for participants with MDD were identical to those used for other participants at the corresponding sites, as described above.

#### Healthy controls

A total of 336 HCs were included from three sites (PKU3: n = 97; PKU6: n = 163; PKU6-CP: n = 76). All HCs had no current or lifetime psychiatric disorders, as assessed using the Structured Clinical Interview for DSM-IV Axis I Disorders, Non-Patient Edition (SCID-I/NP). Exclusion criteria included a history of neurological disorders, substance abuse or dependence, or loss of consciousness lasting more than 5 min; pregnancy, lactation, or plans to conceive, and contraindications to MRI. Acquisition protocols for HCs were identical to those used for patients at the corresponding sites.

### Preprocessing of fMRI

For the HCP-YA and HCP-D datasets, we used the volumetric fMRI data from the official HCP repository, which had been processed using the HCP minimal preprocessing pipeline^81^. The preprocessing pipeline included corrections for gradient distortion, head motion, and EPI distortion, followed by EPI-to-T1w registration and the removal of spatially structured physiological noise via ICA-FIX (https://github.com/Washington-University/HCPpipelines/tree/master/ICAFIX) method^82,83^. Finally, the processed images were normalized to the Montreal Neurological Institute (MNI) 152 standard space using the FNIRT^44^ nonlinear registration algorithm. For the GSP and clinical datasets, preprocessing was performed using fMRIPrep 23.2.1^84^ (https://fmriprep.org), a standardized and automated fMRI preprocessing pipeline that integrates multiple neuroimaging tools to improve reproducibility and facilitate quality control. Preprocessing steps included skull-stripping, motion correction, slice timing correction and spatial normalization to the MNI152 space. The preprocessed GSP data maintained its original isotropic resolution of 3 mm, while the clinical data were uniformly resampled to 2 mm isotropic resolution. Head motion for all clinical participants, as measured by mean framewise displacement (FD), did not exceed 0.5 mm.

### Fine-grained parcellation

#### Construction process

To achieve highly detailed quantification, we first constructed a fine-grained parcellation comprising 7,340 parcels (3,670 per hemisphere) across the cortex, which served as the fundamental spatial units for characterizing regional functional identity expression within our RISE framework. More importantly, the high granularity provides sufficient flexibility and adaptability, allowing each parcel to be mapped to different brain regions defined by multiple existing atlases. This mapping enables our framework to learn regional functional identity from a more integrative perspective, unconstrained by specific single atlas.

Inspired by the work of Romero-Garcia et al.^85^, in which the DK^42^ atlas was further subdivided into 308 parcels, we also performed a finer subdivision based on the DK atlas. However, unlike the seed-based region-growing algorithm used in that study, we employed a spectral clustering based parcellation strategy to promote a more uniform distribution of parcels across the whole cortex. The initial parcellation was performed on the symmetric inflated fs_LR_164k^86^ surface mesh and the standard DK atlas within this space. For each DK region, pairwise Euclidean distances were computed among all vertices to construct a spatial distance matrix. We then applied an improved Equal-Size Spectral Clustering algorithm (ELSARA, https://github.com/anamabo/Equal-Size-Spectral-Clustering) to further subdivide each region into approximately equal-sized subregions (i.e., parcels). This algorithm balanced the size of the resulting subregions by readjusting the labels of neighboring vertices near the boundaries. Given the bilateral symmetry of the fs_LR_164k surface, we performed the parcellation on the left hemisphere surface and then mirrored it to the right hemisphere. Ultimately, we divided each hemisphere into 3,670 parcels, with an average area of approximately 15 mm^2^. This scale was selected to ensure that the parcellation could better accommodate fMRI data across different spatial resolutions. The granularity ensured that all parcels were retained when the parcellation was downsampled to 3 mm isotropic voxel size in volume space, thereby preserving parcel correspondence across different resolutions. Finally, the fine-grained parcellation in surface space was mapped to the MNI152 volume space at a 1 mm isotropic voxel size using the RegistrationFusion method^87^, and the downsampled versions at 2 mm and 3 mm resolutions were also generated. The construction process is illustrated in **Supplementary Fig. 7**.

#### Multi-atlas labeling

We adopted a multi-atlas labeling strategy to provide each parcel with integrative identity priors that are unconstrained by any single atlas. In this way, we ensured that the neural network model was fully aware of the identity diversity of each parcel across different atlases, thereby learning intrinsic regional identity embeddings in the latent space. Specifically, we collected eight widely used brain atlases spanning various parcellation granularities and modalities to capture complementary information about brain organization, including the anatomy-based DK^42^, AAL^43^, Harvard-Oxford^44^ atlases and NM (Neuromorphometrics, Inc. http://Neuromorphometrics.com); the connectivity-based Brainnetome (BN) atlas^45^; the Glasser atlas^13^ based on multimodal MRI; and the Schaefer_200Parcels_7networks (Schaefer200) and Schaefer_400Parcels_7networks (Schaefer400) atlases derived from rs-fMRI FC clustering^46^. All atlases were mapped to the MNI152NLin6Asym 1 mm resolution standard space. For atlases that were originally defined in surface space, the RegistrationFusion method^87^ was used for surface-to-volume mapping. Only the labels of cortical regions were retained in accordance with the scope of our study. Ultimately, these atlases yielded 68, 76, 96, 98, 210, 352, 200, and 400 regions across the whole cortex, respectively, with the number of regions halved within each hemisphere. For the Glasser atlas, which originally comprises 360 regions, the hippocampus was initially excluded to maintain consistent spatial coverage with the other atlases. Furthermore, due to the small size of the parahippocampal subregions, reliable bilateral mapping to the fine-grained parcels could not be guaranteed during subsequent label assignment. Therefore, the three parahippocampal subregions in each hemisphere were merged into adjacent regions, yielding a final set of 352 cortical regions.

Subsequently, we established the label mapping between the fine-grained parcellation and the existing atlases described above. Specifically, for each parcel, we evaluated its spatial overlap with the regions in each atlas and assigned the label of the region exhibiting the maximum voxel overlap. This procedure yielded eight regional labels for each parcel, thereby characterizing its identity profile across multiple dimensions. Given that different atlases exhibit minor discrepancies in local cortical coverage (e.g., slight variations in cortical ribbon boundary definition), the maximum overlap for a few parcels may fall into the background. In such cases, these parcels were assigned the label of the nearest neighboring region based on their centroid distance. For instance, a parcel in the left hemisphere was assigned the labels [0, 35, 11, 24, 60, 126, 76, 153] (labels are encoded starting from 0 to facilitate neural network training), indicating that this parcel belongs to region 0 in the DK atlas, region 35 in the AAL atlas, and so on, corresponding to the coarse regional names [’bankssts’, ‘Temporal_Mid’, ‘MTG, posterior division’, ‘MTG’, ‘rostroposterior superior temporal sulcus (rpSTS)’, ‘STS posterior ventral (STSvp)’, ‘Default_Temp_4’, ‘Default_Temp_6’], respectively. The labeling of parcels in the left and right hemispheres was conducted independently, which ensures better adaptation to regional boundaries. This process yielded a fine-grained cortical identity profile matrix with a dimension of *N_parcels_* × *N_atlases_*. Finally, across all atlases, we computed the geodesic distance from each fine-grained parcel to the centroid of its assigned coarse region. These distances were then normalized by the maximum centroid distance within corresponding regions to facilitate subsequent evaluation of classification performance across different distance thresholds. Additionally, the corresponding Yeo 7 and 17 network^25^ labels were also mapped to each parcel. These labels were not incorporated into model training, but were retained for potential network-level analyses. The complete label mapping correspondence is provided in **Supplementary Table 5**.

### Multifaceted functional profiles

#### Time series extraction

We extracted parcel-wise time series from the preprocessed rs-fMRI data using the Nilearn library^88^ (https://nilearn.github.io). For the HCP-YA and HCP-D datasets, no additional nuisance regressors were implemented as head motion and structural noise had already been removed via the ICA-FIX pipeline. Signal extraction was conducted on the original 2 mm isotropic resolution data and the fine-grained parcellation at the same resolution. Specifically, the blood-oxygen-level-dependent (BOLD) images were first smoothed using a 4 mm full width at half maximum (FWHM) Gaussian kernel. At each time point, the average signal within each parcel was calculated, followed by detrending and band-pass filtering (0.01–0.25 Hz). Given the ongoing controversy surrounding global signal regression (GSR)^89^, we extracted time series both with and without GSR to preserve potentially meaningful information. Functional features derived from signals both with and without GSR were subsequently utilized to build the RISE framework. For the HCP-YA dataset, 290 subjects were selected as the training set for the neural network model, while the remaining 708 subjects served as an independent test set for downstream analyses. The partitioning ensured that individuals from the same family were assigned entirely to either the training or test set, such that the two sets were genetically unrelated. Additionally, a subset of 100 unrelated subjects was selected from the HCP-YA training set, while preserving the original age and gender distributions (IDs are presented in **Supplementary Table 3**). These data were used to jointly filter temporal dynamic features alongside the GSP data in subsequent steps. Following the filtering pipeline described by Tian et al.^37^, time series were extracted from both datasets using the Schaefer200 atlas^46^. For GSP, fMRI data were smoothed with a 6 mm FWHM Gaussian kernel, followed by temporal band-pass filtering (0.01–0.25 Hz) and detrending. Nuisance confounds extracted by fMRIPrep were then regressed out, including the 24 motion parameters (6 rigid-body parameters, 6 temporal derivatives, and 12 quadratic terms), as well as the white matter (WM) and cerebrospinal fluid (CSF) signals. For the clinical dataset, time series extraction involved 8 mm FWHM spatial smoothing, temporal filtering (0.01–0.25 Hz), and the regression of the same confounds as described above, applied both with and without GSR.

#### Functional gradients

Building on evidence that inter-individual differences in functional gradients serve as reliable and predictive features^30–32^, we incorporated individual functional gradients as features to characterize the functional identity of each parcel. First, group-level functional gradients were constructed from the group-averaged parcel-wise cortical FC matrix of the HCP-YA dataset using the BrainSpace (https://brainspace.readthedocs.io/) toolbox^90^ (diffusion embedding approach, sparsity threshold = 0.9). Individual functional gradients were then derived from individual FC matrices using the same approach and aligned to the group gradients via the Procrustes method^91,92^. The top 20 gradients were retained to preserve sufficient variance, yielding 20 gradient values per parcel as features representing individual cortical hierarchy.

### Connectivity

#### Cortico-network FC

Within the cortex, we avoided computing the FC between a given parcel and predefined cortical regions. This is because such an intra-cortical FC profile would introduce data leakage regarding the cortical region to which the parcel belongs (owing to the inherently strongest self-connectivity), thereby hindering the learning of the subsequent representation-learning neural network. Instead, we computed the FC between each parcel and broader cortical areas. In practice, we calculated the Pearson correlation between the time series of each parcel and the network-level mean time series of a set of large-scale cortical functional networks, reflecting their temporal similarity. We computed the FC between each parcel and the Yeo 7 networks, Yeo 17 networks^25^, and another cortical network parcellation comprising 22 networks. This parcellation was based on the 20 canonical functional networks defined in the precision functional mapping (PFM) analysis by Lynch et al.^56^ (hereafter termed the PFM 20 networks), with the Somato-Cognitive Action (SCAN) network split into three independent nodes^93^. This yielded 46 cortico-network FC values per parcel. **Cortico-subcortical/cerebellar FC**. Beyond the cortex, we further extracted the FC between cortical parcels and both subcortical nuclei and cerebellar subdivisions, as another class of features. These non-cortical regions were defined by the Tian Subcortical Atlas (Scale IV; 54 regions)^94^ and the Buckner 17-network cerebellar atlas^95^, yielding a connectivity profile encompassing a total of 71 non-cortical regions.

#### Temporal dynamics

In addition to inter-regional interactions, we leveraged intra-regional dynamics to capture inter-individual differences in intrinsic local brain activity. The hctsa framework^36^ (https://github.com/benfulcher/hctsa) provides a broad range of time series properties spanning distributional characteristics, entropy measures, fractal scaling, autocorrelation, and stationarity, substantially facilitating research in this field. Building upon this framework, Tian et al.^37^ identified a reliable subset from thousands of regional dynamic features, demonstrating its profound potential in capturing individual brain–behavior associations. To distill features tailored to our study from the thousands of raw metrics extracted by the hctsa toolbox, we designed a refinement pipeline that accounts for computational efficiency and feature stability, while reducing redundancy. The preliminary feature selection was conducted on the time series (without GSR) across four runs from 100 HCP-YA subjects (described in the “Time series extraction” subsection of **Methods**), extracted based on the Schaefer 200 atlas. Given that the features would be computed at a highly granular parcellation, computational efficiency was explicitly considered.

The detailed feature refinement pipeline was implemented as follows: (1) First, we retained the features that were among the top 50% most computationally efficient and had a ‘Quality Label’ of 0 (indicating successful extraction across all conditions), resulting in 2,622 features. (2) Tian et al.^37^ employed an intraclass correlation coefficient (ICC) model, ICC (3,1)^96^ to evaluate within-subject reliability across different fMRI runs. Given that our framework was based on a regional classification schema to learn robust regional identity representations, we placed a higher priority on identifying features that exhibit relatively stable patterns across subjects. For each feature and HCP run, values were z-scored across parcels within each subject. ICC (3,1) was then computed with parcels as targets and subjects as raters to assess inter-individual consistency in spatial patterns. ICCs were averaged across the four runs, and 484 features with a mean ICC > 0.5 were retained. (3) Next, to reduce redundancy within feature sub-domains, we performed hierarchical clustering^97^ based on the group-average features and retained up to three features per cluster, according to a composite ranking of ICC and computational efficiency (i.e., features with higher ICC and lower time cost were preferred), leaving 78 features in total. (4) Finally, to enhance the generalizability of the features, we incorporated the GSP dataset, which differed from HCP-YA in data quality and acquisition characteristics, and filtered for metrics with a cross-dataset similarity (Pearson correlation) exceeding 0.5, resulting in a final subset of 49 dynamic features (see **Supplementary Fig. 8** for the flowchart of the refinement pipeline).

#### Classical local activity metrics

We also computed classical metrics of local brain activity, including the amplitude of low-frequency fluctuations (ALFF), fractional ALFF (fALFF)^35^, and regional homogeneity (ReHo)^98^. ALFF quantifies the amplitude of local spontaneous neural fluctuations, whereas fALFF quantifies the ratio of the low-frequency (0.01–0.08 Hz) amplitude to that of the entire frequency range. ReHo measures the regional temporal synchronization among neighboring voxels using Kendall’s coefficient of concordance. These three metrics were computed on BOLD images following preprocessing and nuisance regression. Voxel-level feature maps were first generated and normalized by the global mean value, before being spatially averaged within each parcel to derive the parcel-level features. ALFF and fALFF were calculated using a Python script adapted from the REST toolkit^99^ source code (https://github.com/Chaogan-Yan/REST/blob/master/alff.m), while ReHo was computed via AFNI’s (https://github.com/afni/afni) *3dReHo* command^100^.

#### Feature integration and standardization

For each parcel per individual, we obtained a total of 189 features, comprising 20 gradients, 117 FCs, 49 temporal dynamics properties, and 3 classical metrics. As these features were extracted from time series processed both with and without GSR, this ultimately yielded a final set of 378 features per parcel. The aforementioned feature extraction procedure provided a comprehensive and multi-faceted functional profile of the entire cortex at a fine-grained scale for each individual. A list of all features is provided in **Supplementary Table 6**. This procedure produced a high-dimensional feature matrix (7,340 parcels × 378 features) for each individual. Subsequently, each feature was z-scored across parcels within each individual and clipped to a [−5, 5] standard deviation interval to ensure robustness against extreme outliers. For datasets with multiple rs-fMRI runs (e.g., HCP-YA, HCP-D), we computed features separately from each single run as well as run-averaged features across runs. RISE preferentially uses the run-averaged features for construction.

### Learning of regional functional identity representations

#### Neural network architecture

We developed a neural network framework to learn the intrinsic regional functional identity representations for each parcel (**Fig. 1c**). This framework comprises an encoder module designed to extract latent embeddings and a multi-head classifier with independent classification heads for each atlas. High-dimensional functional features of all fine-grained parcels from training individuals were concatenated row-wise, shuffled, and subsequently fed into the network, with each parcel serving as an independent training sample. Briefly, the network training objective is to predict the regional assignments of every parcel across multiple predefined atlases.

##### Encoder module

The encoder module is a three-layer multilayer perceptron (MLP) with hidden dimensions of 512, 512, and 256. The output of each layer undergoes Layer Normalization (LayerNorm)^101^ followed by a rectified linear unit (ReLU)^102^ activation function before being propagated to the next layer. Driven by the comprehensive input functional profiles and the multi-atlas training framework, the encoder module learns to integrate and map the raw features into a unified latent space that is mutually compatible with classification tasks across multiple atlases. The resulting 256-dimensional outputs are utilized as latent embeddings that characterize the functional identity of each parcel.

##### Multi-head classifier

In alignment with the multi-atlas supervision strategy of this framework, we designed a multi-head classifier consisting of eight parallel classification heads, one for each target atlas. Each head comprised a single fully connected layer, with its output dimension equal to the number of constituent regions in each target atlas. Taking the shared input (the output embeddings of the encoder module), the classifier generates raw logits that are subsequently transformed through a Softmax layer, thereby yielding the normalized probabilities of predicted regional assignments for each parcel.

##### Siamese Network

It is worth noting that the cerebral cortex exhibits inherent inter-hemispheric asymmetry^103,104^. Although the fine-grained parcellation was constructed symmetrically on the cortical surface, strict symmetry could not be guaranteed after mapping back to the volumetric space. Furthermore, the cross-hemispheric regional definitions among different supervision atlases also exhibit spatial asymmetries. Forcing the network to be trained with identical labels across hemispheres would introduce inaccurate identity priors by ignoring potential hemispheric differences. Conversely, training separate models for each hemisphere would cause the embeddings of homologous brain regions to be misaligned within the latent space because of independent random initializations, even if the two latent spaces exhibit similar structures. To address this dilemma, we strategically employed a Siamese network architecture^105^. In practice, features of parcels from the bilateral hemispheres are processed simultaneously via two parallel branches, passing through two identical encoders that share weights. Utilizing the embeddings generated from each branch, two independent sets of multi-head classifiers subsequently output their respective classification probabilities (**Fig. 1c** only illustrates the basic architecture, whereas the complete Siamese network architecture is detailed in **Supplementary Fig. 9**). This design offers a threefold benefit: ensuring the accuracy of the supervision labels, facilitating the intrinsic inter-hemispheric alignment of homologous parcels, and preserving the implicit contralateral variations embedded in raw features.

#### Training strategy

##### Multi-atlas supervision

Each existing atlas defines a set of regional labels from a specific perspective, whereas the objective of our framework is to learn an atlas-agnostic representation of regional functional identity. To this end, we assigned labels to the fine-grained parcels and employed a multi-atlas supervision strategy. This approach provides more integrative priors with sufficient identity diversity for each parcel, effectively driving the network to learn unbiased representations.

##### Loss functions

The loss functions were designed based on the following considerations. Although each parcel was assigned discrete labels, transitions in regional functional identity are inherently continuous. This implies that the conventional categorical cross-entropy loss based on binary one-hot labels is sub-optimal. To ensure spatial continuity in the supervision information, we first smoothed the raw labels of each parcel. Specifically, the smoothed label for each parcel was computed as the geodesic distance-weighted average of its label and those of its *K* nearest neighbors (*K* = 9) on the cortical surface with a Gaussian kernel (*σ* = 4). As a result, the binary label of each parcel, originally encoding hard membership to a given region, was transformed into a probabilistic soft assignment indicating the likelihood of belonging to each specific brain region. This smoothing operation transformed the discrete label assignments into soft, spatially coherent distributions, ensuring that adjacent parcels with similar functional identities receive comparable supervision. Correspondingly, a soft cross-entropy loss function^106^ was employed to effectively optimize the network with these continuous target distributions. For a single classification head (i.e., a specific atlas), the soft cross-entropy loss *L_CE_* for a given parcel *i* is mathematically formulated as:

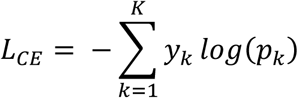

where *K* denotes the total number of target regions of specific atlas. *y_k_* represents the parcel’s true soft label for the *k*-th class, while *p_k_* is the probability predicted by the network.

To further encourage the network to learn a continuous latent space that respects the natural cortical topography, a geodesic distance-based constraint term was introduced. This regularization encourages that the representational similarity between parcels in the latent space is inherently aligned with the spatial autocorrelation properties of the cortex^59^. The similarity matrix *S* was computed as the pairwise cosine similarities of the encoder embeddings, whereas *D* denotes the precomputed inter-parcel geodesic distance matrix. The constraint loss *L_Con_* was defined as the Pearson correlation coefficient between the flattened off-diagonal elements of *S* and *D*:

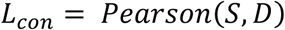

During training, the objective was to minimize *L_con_*. Since geodesic distance and representational similarity are inversely related (i.e., resulting in a negative correlation), minimizing this loss encourages physically adjacent parcels to exhibit higher representational similarity. Additionally, an *L*_2_ regularization loss was applied to the encoder embedding matrix H of each hemisphere. For a single hemisphere, the overall objective function in *L*_ℎ*emi*_ ∈ {*L_LH_*, *L_RH_*} is defined as follows. The *L_CE_* for all classification heads were averaged across all *M* atlases:

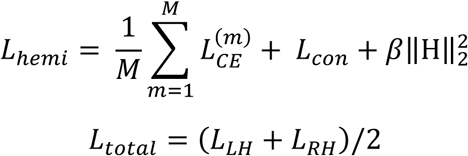

where 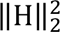 denotes the squared *L*_2_ norm of the embeddings, and *β* is a weight hyper-parameter set to 0.01.

#### Implementation details

The model was trained on a pre-defined training set consisting of 290 HCP-YA subjects. The parcel-level features from all training subjects were pooled and shuffled prior to being fed into the network. Corresponding to the number of features, the input dimensionality of the model was set to 378, and the batch size was set to 512. We employed the AdamW optimizer^107^ with an initial learning rate of 1 × 10^−5^ and a weight decay of 1 × 10^−6^. To mitigate overfitting, a StepLR scheduler was implemented to multiply the learning rate by a factor of 0.8 every 20 epochs. The maximum training epoch was set to 150. Data from 5% of the training subjects were randomly held out as a validation set. With an early stopping strategy employed, training would stop if the validation loss failed to decrease for 20 consecutive epochs. The model was implemented using PyTorch 2.4.1^108^ and all experiments were conducted on an NVIDIA H800 GPU. To ensure the robustness of the results, the model was independently reinitialized and trained 10 times; subsequent analyses were based on the embeddings derived from repeated models.

#### Fine-tuning

The entire training procedure provided a generalizable pre-trained model that can be fine-tuned to adapt to other datasets or specific research questions. For the developmental analysis of this study, the model was fine-tuned on a subset of 149 adult participants (aged > 18 years) from the HCP-D dataset. At this stage, a smaller learning rate of 5 × 10^−6^ was applied with the maximum training epoch of 50, while other parameters remained identical to the HCP-YA training stage. For the clinical dataset, 30% of the HC participants (n = 100) were stratified-sampled by site and sex to serve as the training set for model fine-tuning, using the same configuration as described above. Furthermore, the fine-tuned model was also trained 10 times, each initialized with the corresponding pretrained weights.

### Quantification of individual differences in regional functional identity

#### Individual regional functional identity expression matrix

The embeddings output by the encoder characterized the regional functional identity of individual cortical parcels. Leveraging the trained model, group reference embeddings for each cortical parcel were first constructed by averaging the individual embeddings of the corresponding parcel across training subjects. For the HCP-YA dataset, the group reference embeddings were constructed using the training set of 290 subjects. Similarly, for the models fine-tuned on HCP-D and clinical HCs, the corresponding reference embeddings were established using their respective fine-tuning data. Next, the individual regional functional identity representation matrices were computed as the cosine similarity between each subject’s embeddings and the group reference embeddings. As highlighted by the gray dashed curve in **Fig. 1c**, each row in the individual representation matrix corresponds to a similarity profile computed between the group reference embedding of a specific parcel (e.g., parcel A) and the embeddings of all parcels within this subject, reflecting the degree to which that parcel’s canonical regional functional identity is expressed across different cortical locations in the individual brain. Since reference embeddings were constructed separately for each hemisphere, the similarity was calculated within the same hemisphere. The repeated models generated a set of expression matrices for each individual, which were subsequently averaged to form the subject’s final expression matrix.

#### Calculation of RSI

For RSI calculation, considering the existence of individual topographic variations of functional regions, quantifying regional identity expression cannot rely on fixed group-level spatial location. To capture individual differences in expression strength while remaining robust to topographic shifts, RSI was defined as follows. For a specific parcel (e.g., parcel A), RSI was quantified as the sum of expression levels (i.e., similarity values) exceeding an adaptive threshold within the corresponding row of the expression matrix, where contributions above the threshold reflect ‘matched’ parcels (**Fig. 1c, right panel**). Conceptually, this metric reflects the degree to which the canonical regional functional identity of the observed parcel is expressed in an individual. As illustrated by the cases in **Fig. 1c**, this quantification approach is intrinsically robust to inter-individual topographic shifts because it focuses on the aggregate contribution, regardless of which specific cortical locations contribute to the sum. To adapt to varying distributions across different datasets, we developed an adaptive thresholding algorithm based on the embedding similarity distribution of the reference training set, enabling the robust selection of highly correlated parcels within the latent space. The adaptive threshold was defined as the averaged 99th percentile of the similarity values (i.e., the lower bound of the top 1% values) across all rows within the group-averaged expression matrix of the training set. Given that the cortex exhibits widespread similarity, this threshold strategy was designed to exclude weakly correlated parcels reflecting non-specific identity overlap, retaining only matching parcels within the high-similarity tail of the distribution to highlight individual differences.

Analogous to the quantification of GMV in VBM, which quantifies local volume differences relative to a group template, the raw RSI values for each parcel were subsequently divided by the group-averaged RSI or, in the developmental and clinical analyses, by the mean RSI of the adult and healthy fine-tuning subjects, respectively, yielding relative RSI values. This normalization would not affect cross-subject or between-group comparisons of local RSI; it merely transformed the values into a unified scale and accounted for baseline differences. Ultimately, by quantifying the expression of each parcel’s canonical functional identity in the individual brain, we obtained an RSI matrix of dimensions subjects × parcels, with each row representing an individual whole-cortex RSI map. In addition, we proposed a multi-bin RSI variant designed to retain richer distributional information from the expression profile. Rather than computing a single sum of similarity values above the adaptive threshold, the range from the adaptive threshold to 1 was partitioned into ten equal-interval bins, and the sum of similarity values within each bin was computed separately for each row of the individual expression matrix. In downstream analyses, the RSI map (single-bin) was used for visualization and parcel-level comparisons, while the multi-bin variant was mainly employed for regression and classification modeling, enabling finer capture of subtle individual differences.

### Validation of the RISE framework

#### Evaluation of the classification accuracy

Considering the inherent individual variation, we evaluated the group-level classification performance of the model to verify whether it could learn stable regional functional identity. We first computed the group-averaged functional features for each parcel in the HCP-YA test set, and evaluated classification accuracy at the group level to assess whether the framework could identify the generalizable group-level reference embeddings for each parcel. The regional label with the highest predicted probability was assigned as the predicted label for each parcel. Classification accuracy was quantified as the agreement between predicted and ground-truth labels across all parcels and multi-atlas classification tasks. Given that regional identity transitions are inherently gradual rather than abrupt at region boundaries, we further stratified parcels by their geodesic distance to the regional centroid, under the assumption that parcels closer to the centroid possess more stable and discriminable identities.

Specifically, for each atlas, percentile thresholds were computed from the normalized centroid distances of all parcels. Classification accuracy was then evaluated by progressively narrowing the analysis to parcels closer to the regional centroid, from the 100th to the 10th percentile in steps of 10 percentile points. Together, the accuracy evaluation was systematically conducted across two dimensions: atlas scale (from coarse to fine) and distance to the regional centroid. By randomly permuting the parcel labels within each subject, we evaluated the chance-level accuracy. This permutation procedure was repeated 100 times, and the resulting accuracies were averaged across all repetitions. Additionally, we independently evaluated the classification performance of distinct feature categories, including functional gradients, cortico-subcortical/cerebellar FC, cortico-network FC, and intra-regional dynamic properties. Classification accuracy was also evaluated on the HCP-D dataset. The 492 subjects aged ≤ 18 years were divided into 20 age-ordered groups of 25 subjects each, except for the oldest group. For each age group, we evaluated classification accuracy separately for each atlas using the 50% of parcels with the lowest normalized distances to their respective regional centroids and calculated Spearman’s rank correlation (*r*_s_) between classification accuracy and the mean age of the corresponding group.

#### UMAP visualization of regional functional identity embeddings

To validate that the learned embeddings captured regional-specific identity, we used UMAP^47^ to project the latent embeddings of HCP-YA training and test subjects into a 2D space for visualization. To construct the sample sets for visualization, ten subjects were randomly sampled from the training set and their embeddings were averaged; this procedure was repeated 10 times, yielding a total of 73,400 samples. The same procedure was applied to the test set. Then, a UMAP model was fit on the training-set samples using the umap-learn package (https://pypi.org/project/umap-learn/; n_neighbors = 40, min_dist = 2, spread = 3.5) and also applied to the test-set samples. Since the neural network was trained under multi-atlas supervision, the resulting embeddings encode an integrative identity. For visualization clarity and color discriminability, parcels were annotated using the DK atlas labels and color scheme. Only 50% of the parcels with the lowest normalized distances, which exhibit more stable functional identities, were included for UMAP fitting and visualization (**Fig. 2a**).

To assess whether individual samples exhibited region-specific enrichment in the low-dimensional space corresponding to their RSI maps, we visualized several representative subjects from the test set and compared their spatial distribution density with the group-level reference. Specifically, the embeddings of all parcels from both individual subjects and the training-set group average were projected into the same 2D space using the previously fitted UMAP model. Using the shared 2D coordinates, we estimated the spatial probability density separately for individuals and the group-level reference using gaussian_kde (bandwidth parameter bw = 0.3) of SciPy (https://pypi.org/project/scipy/). We then calculated the density ratio between the individual and group reference distributions at each individual data point and applied a log_2_ transformation to derive a relative density score. For visualization, the group-level distribution was rendered as a gray background, with only individual points showing positive log₂ density ratios overlaid and colored according to these ratios (**Fig. 2d**). This analysis directly translates individual differences in regional identity expression into distributional density differences in the low-dimensional embedding space. The abbreviations and full names of DK atlas regions used for UMAP annotation are provided in **Supplementary Table 1**.

#### Individual identification

To evaluate whether RSI could capture stable inter-individual differences, we performed a cross-day individual identification (i.e., fingerprinting^109^) analysis on the HCP-YA test set. First, individual multi-bin RSI metrics were derived from independent runs; the entire pipeline, comprising neural network training, group-level reference embedding construction, and final RSI computation, was executed completely independently across runs. Next, we selected 100 unrelated subjects with minimal mean head motion, evaluated via FD. For each subject, Day 1 and Day 2 RSI were obtained by averaging RSI values derived from the two runs acquired on each day, respectively, and both were subsequently z-scored across subjects. Pearson correlation coefficients were then computed between the Day 1 RSI of each subject and the Day 2 RSI of all subjects, yielding an N × N similarity matrix (N = 100). A subject was considered correctly identified if the highest correlation was with the same subject’s pattern from the other day. Identification accuracy was defined as the proportion of correctly identified subjects and calculated in both directions, with each day’s data serving in turn as the reference set and the other day’s data as the target set. The mean accuracy across the two directions was reported. Additionally, a network-independent baseline was established using raw features, in which RSI values were computed following the same pipeline. The averaged raw features across all training-set subjects served as the group reference, and individual-to-group similarity matrices were computed directly from the parcel-level raw features.

#### Association with principles of cortical organization

The individual variation map was computed as the parcel-wise inter-subject variance of RSI maps, after controlling for age and sex, across the HCP-YA test set. To examine the spatial correspondence between the distribution of RSI variation and macroscale cortical organizational patterns, we correlated the RSI variation map with G1^28^ (i.e., the S-A axis) and the cortical myelin map. The G1 map was obtained from the publicly available Neuromaps^110^ repository, and the myelin map was derived from the HCP-YA group-averaged T1w/T2w ratio^81^. For both reference maps, the vertex-wise values in the original fs_LR_32k surface space were averaged within each parcel to obtain parcel-level values. Pearson correlation coefficients were then computed between the RSI variation map and both cortical maps, with statistical significance assessed using spin tests (5,000 permutations)^111^ to account for the spatial autocorrelation inherent in cortical surface.

### RSI-based analysis of individual differences

#### Prediction of individual behavioral phenotypes

We evaluated the capability of utilizing RSI as features to predict behavioral phenotypes, based on the comprehensive behavioral scores provided by the HCP-YA dataset. Specifically, a total of 61 behavioral phenotypes were included, covering a wide range of domains including alertness, motor and sensory function, emotion, personality, cognition, and task performance. The full list of phenotypes is presented in **Supplementary Table 2**. To better capture inter-individual variations during behavioral prediction, we adopted the multi-bin RSI for the behavioral prediction analysis. To ensure a robust evaluation, we implemented the 10-fold cross-validation for each phenotype on the 708 test subjects of the HCP-YA dataset (**Fig. 3a**). Within each fold, covariate regression (age and sex) and standardization were performed after data splitting to avoid data leakage. For each phenotype, a Ridge regression model implemented using scikit-learn^112^ (https://scikit-learn.org/stable/, version 1.3.2) was then trained and applied to the held-out test fold. Nested cross-validation was applied to search for the optimal regularization parameter *α* within the training set. The procedure was repeated 10 times to account for randomness in fold assignment. Prediction performance was evaluated as the Pearson correlation between the predictions and the true individual behavioral scores. The mean performance across repetitions was computed, and the significance was assessed using permutation tests (5,000 permutations, FDR-corrected).

In addition, we evaluated the predictive performance of the classic VBM approach. Local GMV metrics were extracted using the CAT12 toolbox^113^ (https://neuro-jena.github.io/cat/) based on T1w images. Prediction was performed following the same procedure described above, with age, sex, and total intracranial volume (TIV) included as covariates. We compared prediction performance between RSI and GMV on the union of phenotypes that were significantly predicted (*P* < 0.05, FDR-corrected) with *r* > 0.1 by either method, using a two-sided paired t-test. Additionally, as RSI is a phenotype derived from integrated rs-fMRI readouts, we compared its prediction performance with that of single readouts using the same cross-validation pipeline. Because the most predictive single readout may vary across behavioral phenotypes, the best single readout was selected for each phenotype and outer cross-validation fold based on the mean validation coefficient of determination (R²) across inner folds and evaluated on the held-out subjects. Mean prediction correlations were compared across all 61 phenotypes and, separately, across the 16 cognitive phenotypes. Relative improvements over the single-readout and GMV were calculated.

#### Behavioral association maps

Across subjects, we calculated the Pearson correlation between local RSI and individual behavioral scores, generating behavior-specific brain-behavior association maps. These maps demonstrate the relationship between inter-individual RSI variation and behavioral capabilities. Specifically, regions exhibiting a positive correlation in the map indicate that, among these subjects, higher RSI values at these parcels are associated with higher scores on the corresponding behavioral phenotype. To functionally annotate the behavioral association maps, we performed a meta-analytic decoding analysis using Neurosynth^52^ term-based activation maps. For each behavioral association map, parcels with absolute correlation values in the top 1% were selected as the regions of interest (ROI). This ROI mask was subsequently projected back into the volumetric space according to the fine-grained parcellation. Neurosynth activation z-maps, thresholded at *P* < 0.01 (FDR-corrected), were used as activation masks. For each term, spatial overlap was quantified as the proportion of ROI voxels covered by the term’s activation mask. Terms were ranked by their overlap scores, and the top 15 terms were visualized as a word cloud to summarize the functional and behavioral associations. For comparison, we applied the same association mapping and meta-analytic decoding procedures to GMV.

#### Validation using task-evoked activations

Furthermore, we utilized the individual task-specific contrast maps provided by the HCP-YA dataset to independently validate whether the inter-individual differences reflected by the RSI could be supported by actual activation patterns during related tasks. 684 subjects from the test set with complete contrast data were included in the analysis. We validated the functional and behavioral relevance of RSI in the higher-order cognitive domain based on the previously published mask of core MD system^53^. By computing the total RSI within the MD system for each subject, we selected two contrasting groups comprising individuals with the top 20% (High-RSI) and bottom 20% (Low-RSI) of RSI metrics. Subsequently, we extracted the individual mean activation values from the significantly activated regions (*Z* > 2.32) across three MD-associated task contrasts (Math - Story, Relational - Match, and 2BK - 0BK)^51^. These contrasts captured the key cognitive components that characterize the MD system, involving mathematical reasoning, relational processing, and working memory. Before group comparison, the effects of age and sex were removed. We then tested whether the High-RSI group exhibited stronger task activations than the Low-RSI group (Mann–Whitney U test, one-sided, FDR-corrected). We also compared the two groups in terms of task performance. Specifically, cognitive scores (’Language_Task_Acc’, ‘Relational_Task_Acc’, ‘WM_Task_Acc’) were compared between the High-RSI and Low-RSI groups. Statistical significance was determined using a one-sided Mann–Whitney U test with FDR correction.

#### Tracking developmental changes using RSI

After fine-tuning the network model with HCP-D adult data, we computed the whole-cortex RSI maps for the developing subjects in the HCP-D test set (aged ≤ 18 years), which were then normalized by the mean RSI of the adults for each parcel. To assess the developmental sensitivity, we performed a brain age prediction experiment using individual multi-bin RSI profiles. A Ridge regression model was implemented using scikit-learn with nested 10-fold cross-validation, where the inner loop was used to search for the optimal regularization parameter *α*. To avoid data leakage, covariate regression (sex) and standardization were performed after data splitting within each fold. Prediction performance was evaluated using the Pearson correlation (*r*) and the MAE between the predicted and chronological ages. We further investigated how inter-subject variation in RSI evolves across development. To capture continuous age-related changes, we employed a sliding window approach. Each window comprised a center subject, the 10 nearest younger subjects, and the 10 nearest older subjects. Window centers were restricted to subjects with at least 10 younger and 10 older subjects in the dataset, ensuring that all windows remained within the observed age range. Within each window, the inter-subject variance of RSI was computed for each parcel. Spearman correlation was then computed between the parcel-wise variances and the central subject’s age across all windows, producing a parcel-wise map of age-related changes in inter-individual RSI variation.

### Characterizing RSI deviations in psychiatric disorders

#### Classification of patients and HCs

The disease-related analyses were conducted on the patient cohort and a held-out set of HCs, excluding the 100 HCs previously utilized for model fine-tuning. Classification models were trained using multi-bin RSI as input features. The NeuroCombat approach (https://github.com/Jfortin1/neuroCombat)^114,115^ was applied to correct for multi-site distributional shifts. To assess whether RSI profiles could discriminate patients with psychiatric disorders from healthy participants, we performed binary classification using SVM classifiers with a radial basis function (RBF) kernel, implemented in scikit-learn. Classification performance was evaluated using 10-fold nested cross-validation, with the regularization parameter (*C*) optimized within the inner cross-validation loop. Given the high dimensionality of the input features, *L*1-regularized logistic regression was applied to the training set within each fold for feature selection, retaining only features with non-zero coefficients to mitigate overfitting. The confounding effects of age and sex were removed during model training. To mitigate the impact of class imbalance, random resampling was applied exclusively to the training set within each fold to balance class sizes, while the test set maintained its original distribution. Model performance was quantified as the mean and standard deviation of the AUC. Statistical significance was assessed via permutation tests, in which diagnostic labels were randomly shuffled 5,000 times to generate a null distribution.

#### RSI deviation patterns in psychiatric patients

To examine RSI deviation patterns in psychiatric patients, we computed disease-specific Cohen’s *d* maps^20,116^ (Patients − HCs) for each disorder separately, after controlling for the effects of site, sex, and age. Spatial correlations (Pearson’s *r*) between disease-specific maps were then computed across disorders, with statistical significance evaluated using spin tests (5,000 permutations). Given the significant spatial correlations observed across disease-specific maps, we derived a transdiagnostic Cohen’s *d* map by treating patients with SCZ, BD, and MDD as a combined disease group. To emphasize region-specific deviations shared across disorders, individual RSI maps were mean-centered before computing the transdiagnostic map. We further examined the spatial correspondence between positive and negative deviation areas in the transdiagnostic Cohen’s *d* map and canonical functional networks. Binary masks were extracted for positive and negative deviations separately, and *Dice* overlap coefficients were computed between each mask and the Yeo 7 networks^25^ and PFM 20 networks^56^. Statistical significance was assessed using spin test (1,000 permutations). Furthermore, based on the identified top overlapping networks, we used a two-sided Mann–Whitney U test to assess whether the average mean-centered RSI within each network showed a significant deviation in patients.

#### Spin permutation tests

To rigorously assess the statistical significance of spatial correspondence between cortical maps while controlling for spatial autocorrelation, we employed spin permutation tests using the Alexander-Bloch method^117^ implemented in the Neuromaps toolbox (https://github.com/netneurolab/neuromaps)^110^. Based on the parcel centroids of our fine-grained parcellation, null distributions were generated by applying random rotations to the spherical coordinates. Two-sided *P*-values were calculated as the proportion of surrogate correlations whose absolute value exceeded the observed correlation.

#### Writing

Large language models (LLMs) were used to improve the clarity and language of the manuscript, and all content was carefully reviewed and edited by the authors.

## Data availability

The Human Connectome Project Young Adult dataset is available at the Human Connectome Project repository (https://www.humanconnectome.org/study/hcp-young-adult/document/1200-subjects-data-release). The Lifespan Human Connectome Project Development dataset is available through the National Institute of Mental Health Data Archive (https://nda.nih.gov/ccf). The Brain Genomics Superstruct Project open-access dataset is available from Harvard Dataverse (https://dataverse.harvard.edu/dataverse/GSP).

## Code availability

The code for RISE is publicly available at https://github.com/tyzhang97/RISE/tree/main. The repository provides callable functions and usage tutorials covering the entire pipeline, from functional feature extraction and neural network training to RSI calculation, along with the fine-grained parcellation and other atlas resources. RISE is also available as a Python toolbox at https://pypi.org/project/risebrain/.

## Acknowledgements

This work was supported by the STI2030-Major Projects (2022ZD0211900), the National Natural Science Foundation of China (82571710, 82330042 and 82441005), the Beijing Nova Program (20250484761) and the Beijing High-Level Innovation and Entrepreneurship Talent Support Program (G202532216). This study used data from the following resources. The Human Connectome Project, WU-Minn Consortium (principal investigators David Van Essen and Kamil Ugurbil, award 1U54MH091657), was funded by the 16 NIH Institutes and Centers that support the NIH Blueprint for Neuroscience Research and by the McDonnell Center for Systems Neuroscience at Washington University. The Human Connectome Project in Development was supported by the National Institute of Mental Health of the National Institutes of Health under Award Number U01MH109589 and by funds provided by the McDonnell Center for Systems Neuroscience at Washington University in St. Louis. The 2.0 Release data used in this study came from DOI 10.15154/1520708. The Brain Genomics Superstruct Project of Harvard University and the Massachusetts General Hospital (principal investigators Randy Buckner, Joshua Roffman, and Jordan Smoller) provided data for this study, with support from the Center for Brain Science Neuroinformatics Research Group, the Athinoula A. Martinos Center for Biomedical Imaging, and the Center for Human Genetic Research. Twenty individual investigators at Harvard and MGH generously contributed data to the overall project.

## Author contributions

A.L., Y.Z. and W.Y. led the project. A.L. and T.Z. developed the study concept and methodology. T.Z., A.L., Y.P. and S.H. conducted the analyses, with support from X.T., C.D. and Y.G. T.Z. implemented the RISE toolbox. T.Z. and A.L. created the figures and wrote the manuscript. Y.P., S.H., C.D., Y.H., Y.M., T.G., K.L., Y.Z. and W.Y. participated in discussions of the results and the manuscript. N.L. and B.L. provided feedback on the analyses. H.Y., Y.Z. and W.Y. contributed to clinical data collection.

